# Hazard ratios can be gamed to inflate aging clock performance

**DOI:** 10.64898/2026.12.03.771124

**Authors:** Lucas Paulo de Lima Camillo, Julian Reinhard, William Marella, Kejun Ying, Steve Horvath, Raghav Sehgal

**Affiliations:** School of Clinical Medicine, University of Cambridge, Cambridge, UK; University of Cologne, Cologne, Germany; Columbia University, New York, NY, USA; Stanford University, Stanford, CA, USA; Department of Medicine, Division of Geriatrics, David Geffen School of Medicine, University of California, Los Angeles, CA, USA; Hinda and Arthur Marcus Institute for Aging Research, Hebrew SeniorLife, Harvard Medical School affiliate, Boston, MA, USA

## Abstract

The hazard ratio (HR) is commonly used in survival analysis to compare the performance of biomarkers. We found two hacks that artificially inflate the statistic, prompting a change in how the second phase of the Biomarkers of Aging Challenge was scored. A rank-preserving transformation and blending scores with age can raise the HR of aging clocks by orders of magnitude without improving their prognostic power. We propose a robust transform that makes HR calculation resistant to the hacks. This is a cautionary analysis of the flaws of this widely used metric in the context of longevity research.

---

One of the central goals in the field of biomarkers of aging is to create models that predict future mortality and morbidity[1]. Their predictive performance is commonly evaluated using the hazard ratio (HR) per standard deviation (SD) (hereafter HR_SD_), calculated with Cox proportional hazards (CPH) models adjusted for chronological age and other relevant variables[2]. A higher HR is usually interpreted as a better clock. We show here that simple, surreptitious transformations can game this statistic by orders of magnitude.

Such HR gaming was demonstrated in Phase 2 of the Biomarkers of Aging Challenge[3]. The mortality leaderboard initially ranked teams by their largest age-adjusted HR_SD_. After informing the organizers, two of us (J.R. followed by L.P.D.L.C.) pushed the HR close to 1000 without meaningfully improving our biomarkers, using independent methods (Fig. 1a,b). This necessitated switching out the competition metric and extending the competition timeline. For reference, one of the highest HRs known is the 25 times greater risk of lung cancer mortality due to smoking[4].

**Figure 1:**
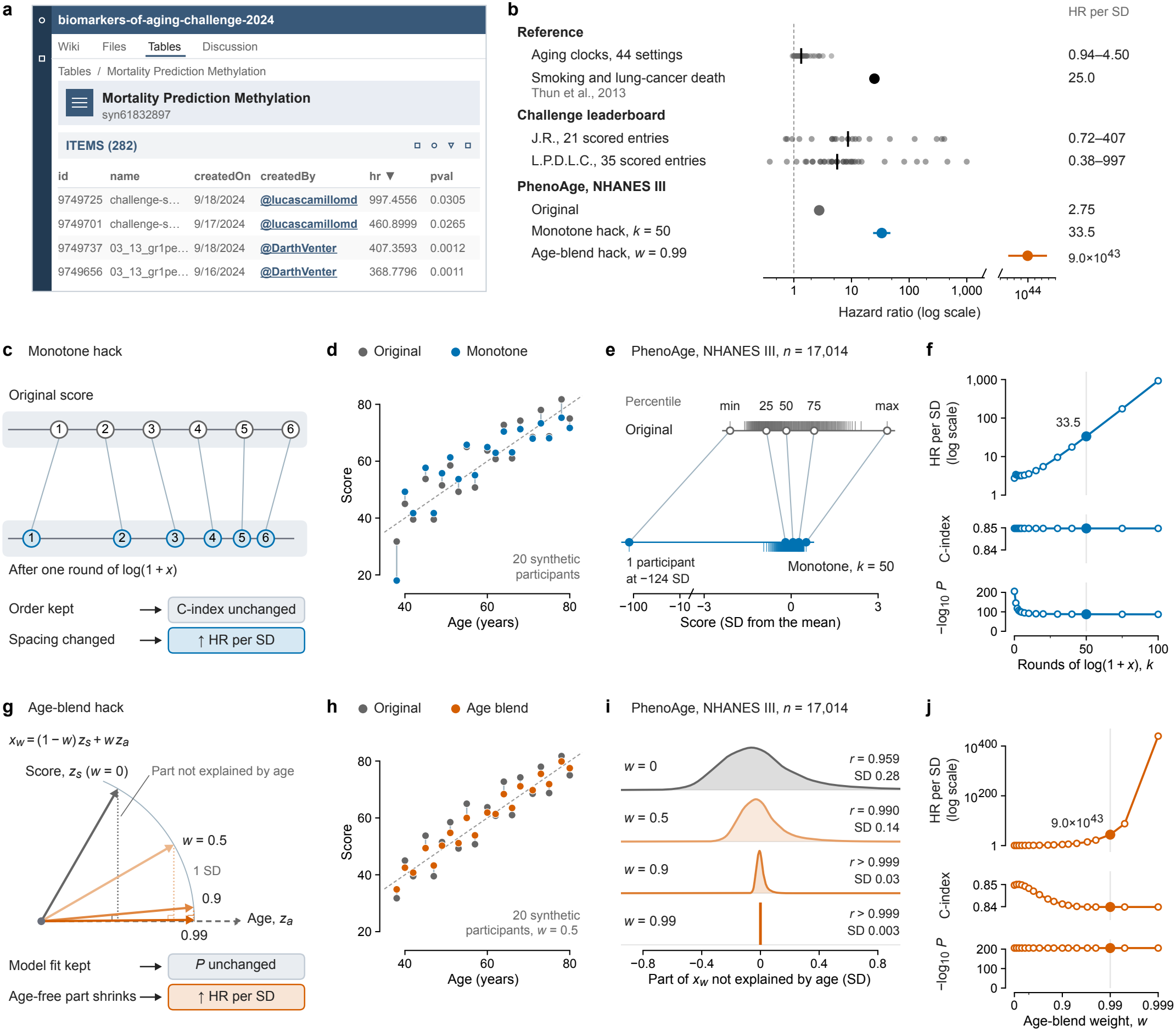
Two hacks inflate the HR of aging clocks. **a**, Mortality leaderboard of the Biomarkers of Aging Challenge, redrawn from the public Synapse table (syn61832897). **b**, HR_SD_ of the original scores in the 44 settings, every Challenge entry with a reported HR by J.R. (21) and L.P.D.L.C. (35), and NHANES III PhenoAge (n = 17,014; 7,551 deaths) before and after each hack (95% CIs), with the relative risk of lung cancer death for current versus never smokers for reference[4]. Ticks mark medians. **c**, The monotone hack keeps the order of participants, and hence the C-index but changes the spacing of their scores after one round of log(1 + *x*). **d**, The monotone hack on 20 synthetic participants. **e**, NHANES III PhenoAge scores before and after *k* = 50 rounds of log(1 + *x*), joined at the minimum, quartiles and maximum. Ticks mark quantiles of each distribution, and the axis is compressed below *−*3 SD. **f**, HR_SD_ and *−*log_10_ Wald *P* from CPH models adjusted for linear age, and the C-index of the score alone, across 15 values of *k*. **g**, The age-blend hack turns the score towards age until the two are almost collinear (unit vectors for *w* = 0, 0.5, 0.9 and 0.99, for a score with age correlation 0.5). It leaves the adjusted fit unchanged and rescales the log HR_SD_ by SD(*x*_*w*_ )*/*(1*− w*), where *w* is the age weight, *z*_*s*_ and *z*_*a*_ are the standardized score and age, and *x*_*w*_ is the blend. **h**, The age-blend hack on the same synthetic participants (illustrative *w* = 0.5). **i**, Densities, scaled to equal height, of the part of *x*_*w*_ not explained by linear age in NHANES III PhenoAge, with the correlation *r* of *x*_*w*_ with age and the SD of that part. **j**, Analytic HR_SD_ and *−*log_10_ Wald *P*, and the C-index of the blend alone, across blend weights up to 0.999. In **f** and **j**, filled markers and vertical lines show the analysed settings (*k* = 50; *w* = 0.99) in the rest of the paper.

The first hack is a monotone transformation that preserves the ranking but changes the spacing between the scores (Fig. 1c,d). By concentrating variance in a few extreme observations, HR_SD_ increases (Fig. 1e). This can be done with multiple different transforms, though we found log(1 + *x*) to be the most effective (Extended Data Fig. 1). The second hack is a weighted average between the predictions and chronological age (Fig. 1g,h). Because age is already in the CPH model, age-blending changes the score’s unit without modifying the model fit so the *P* value stays the same (Methods). More generally, for a score with age correlation *r*, the log of HR_SD_ equals that of its age-adjusted residual (age acceleration) divided by 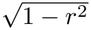 (Fig. 1i; Methods). Clocks that track age closely therefore receive a larger HR_SD_ without any gaming. The same principle applies when blending the score with any covariate already included in the CPH model. Additionally, while primarily we show extreme cases, milder versions already inflate HR_SD_. An age weight of 0.5 raised it by a median of 22% and up to 4.3-fold, and a single log(1 + *x*) by a median of 5% and up to 1.9-fold (Extended Data Fig. 2; Supplementary Table 3).

As an illustrative example, we calculated blood-chemistry PhenoAge[5] in NHANES III (n = 17,014; 7,551 deaths). Both hacks display a dose-dependent increase in HR_SD_, going from the original 2.75 (95% confidence interval (CI) 2.58–2.94, *P* = 4.0*×*10^*−*206^) up to 930 for the monotone hack and more than 10^439^ for the age-blend hack (Fig. 1f,j). For the rest of the manuscript, we fixed the number of monotone transform iterations to 50 and the weight for the age-blend hack to 0.99 (Extended Data Fig. 2). With those parameters, HR_SD_ was raised to 33.5 (23.7–47.3, *P* = 2.5*×* 10^*−*88^) and to 9.03 *×* 10^43^ (1.39 *×* 10^41^–5.86 *×* 10^46^, *P* = 4.0 *×* 10^*−*206^) respectively in NHANES III (Fig. 1b,f,j). Direct fits of the age blend already stop reaching the optimum from *w* = 0.85 for NHANES III PhenoAge, so the age-blend results at *w* = 0.99 come from the analytic formula (Methods).

To ensure generalizability, we attempted both hacks with DNA methylation, transcriptomic, proteomic, and blood-chemistry clocks in nine datasets, giving 44 combinations of clock, dataset, and endpoint (hereafter settings; Supplementary Table 1). All endpoints were mortality except for MESA, with type 2 diabetes and atrial fibrillation. Under the monotone hack, Harrell’s concordance index (C-index)[6] and the rank-based signed Royston–Sauerbrei 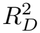 [7] stayed fixed by definition (Extended Data Figs. 2 and 3) while the median fold change (hacked HR_SD_/original HR_SD_) was 15.5 (interquartile range 1.31–75.4) with the largest value of 40,700 (Fig. 2a,b; Extended Data Fig. 4). This inflation rests on the few participants with the lowest scores and comes with wider CIs. The age-blend hack was even more effective, reaching over 10^64^ with unchanged *P* values (Extended Data Figs. 5 and 6). Because the blended score tracks age and can affect the ranking, it also often increased the C-index, in 26 of 44 settings, and 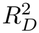, in 24 of 44 (Fig. 2c; Extended Data Figs. 2 and 3).

**Figure 2:**
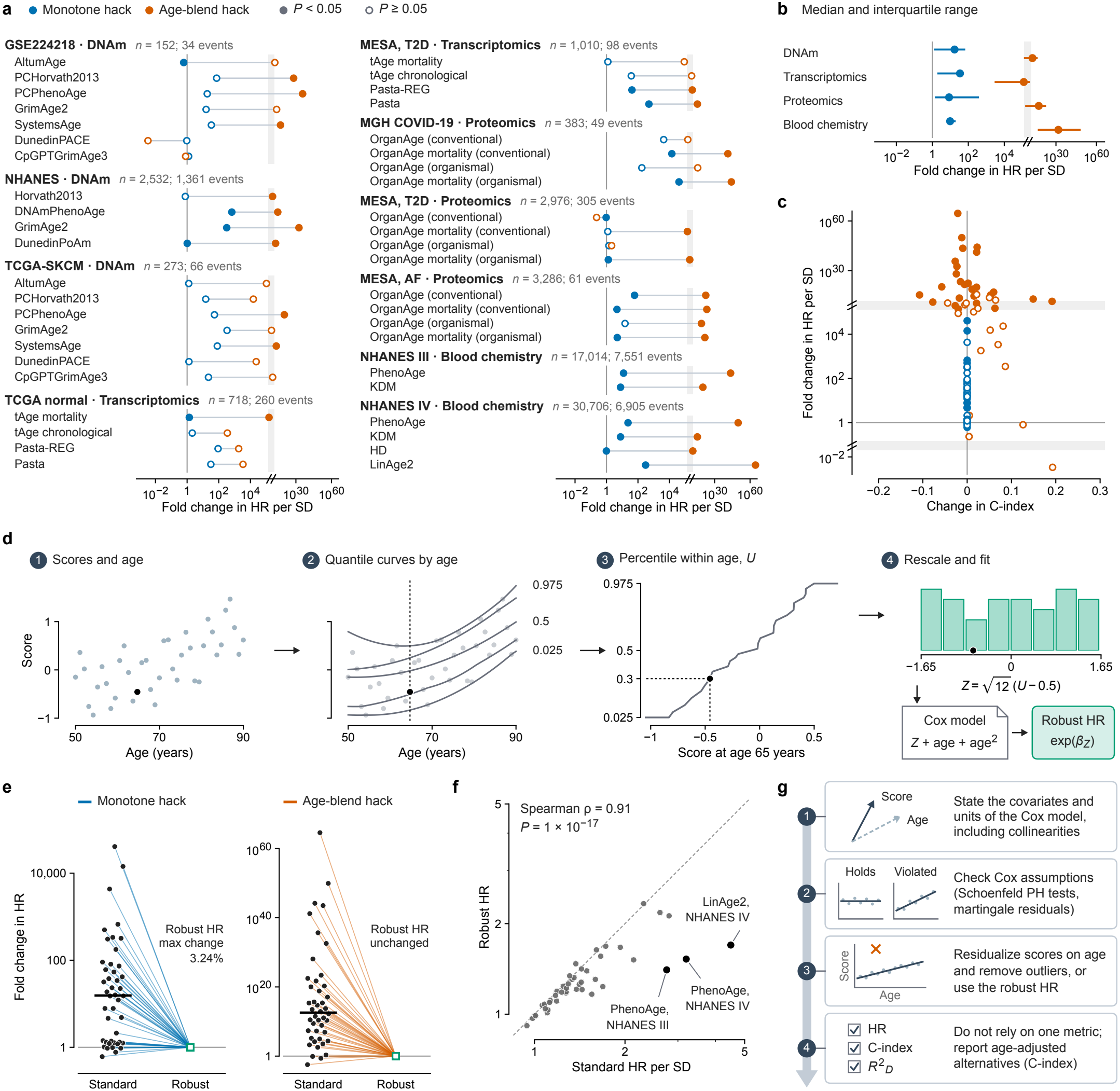
The hacks generalize across clocks and cohorts but do not work with a robust HR. **a**, Fold change (hacked HR_SD_/original HR_SD_) under the monotone and age-blend hacks in each of the 44 settings, grouped by cohort and measurement type with the numbers of participants (n) and events. Filled markers show hacked HR_SD_ with nominal Wald *P <* 0.05, and open markers *P≥* 0.05. Events are deaths, except incident treated type 2 diabetes (T2D) and incident atrial fibrillation (AF) in MESA. **b**, Medians (dots) and interquartile ranges (bars) of the fold changes by measurement type, on the log_10_ scale. **c**, The same fold changes against the change in C-index (hacked minus original, score alone), with markers as in **a. d**, Construction of the within-age percentile *U* for 39 synthetic participants, with five of the 39 fitted quantile curves and one highlighted participant; step 4 rescales 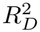 and fits a CPH model with *Z*, age and age^2^. **e**, Fold change of the standard HR_SD_ (each setting is a dot; bars are medians) and of the robust HR (squares) under each hack in the 44 settings. **f**, Robust HR versus standard HR_SD_ for the 44 original scores on logarithmic axes, with identity line (dashed) and Spearman’s *ρ* with its *P* value. **g**, Four recommendations for mortality analyses of aging clocks (PH, proportional hazards; 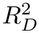, Royston–Sauerbrei explained variation).

HRs are popular because they are intuitive and capture magnitude, which is not the case with the C-index. Hence, we propose a robust calculation that is resistant to both hacks (Fig. 2d). We replaced each score by its estimated percentile within age using quantile regressions (Methods). Whilst regressing linear age out of the score shielded HR_SD_ from the age-blend hack, it did not for the monotone hack (Extended Data Fig. 7). The robust transformation resisted both, changing by at most 3.2% (Fig. 2e, Extended Data Fig. 7). In simulations where the ground truth HR is known, the robust HR was smaller than the standard HR_SD_ (1.33 at a true HR of 1.5), as expected from the age correlation of the simulated score (Methods). Each calculation recovered its own reference value, with 95% CIs covering it in 92–96% of replicates (Extended Data Fig. 8a). In the real data, the two ranked the 44 original scores similarly (Spearman *ρ* = 0.91; Fig. 2f). For these original scores, the robust HR was also close to the HR per SD of age acceleration (median difference 0.4%, range *−*10% to +10%; Spearman *ρ* = 0.97).

Given what we have shown, we have a list of recommendations for the field (Fig. 2g). First, clearly state the covariates and units for the CPH model, including any obvious collinearities. Second, test the assumption of the CPH model behind the HR calculation, namely that the hazards are proportional. For example, we found that this assumption was violated for blood-chemistry PhenoAge and LinAge2 in the NHANES datasets (Extended Data Fig. 9). Martingale-residual plots can also alert to the inappropriate nature of the linear CPH fits (Extended Data Figs. 10 and 11). Third, residualize the predictions on the adjustment covariates (e.g. chronological age) before standardization as the default and remove blatant outliers based on the distribution of the scores that would skew the SD, or apply our proposed robust transformation. Fourth, do not rely on a single metric to claim superiority and clearly show alternative time-to-event statistics. These should be adjusted for age as well, because the C-index of the score alone rewards age content.

This study has limitations and strengths. Not all clocks were trained to predict mortality and not all samples were derived from blood. Several clocks were built to predict chronological age or the pace of aging, so a weak association with death is not surprising for them. We also did not test the combinatorial impact of extra covariates beyond age in the HR inflation. The robust transformation conditions on age only but with further covariates in the CPH model, the percentile step should condition on them as well. Strengths include the breadth of aging clocks and data modalities used, alongside a real-world example of the gaming taking place in the Biomarkers of Aging Challenge. Overall, this shows a cautionary tale of how aging clock scores can be gamed without meaningful biological improvement.

## Online Methods

### Biomarkers of Aging Challenge leaderboard

Version 1 of the Phase 2 leaderboard (Synapse syn52966292, 7 August 2024) ranked each team by its largest HR among entries with *P <* 0.05. The scoring code used Biolearn[2] to z-score each submission and fitted a CPH model with the score and age. The public scoring table (Synapse syn61832897; https://www.synapse.org/Synapse:syn61832897) shows our HRs, with a maximum of 997.5. On 19 September 2024, the organizers changed the leaderboard and the scoring code to the C-index of the submitted score[3].

### Datasets

Seven cohorts came from the Gene Expression Omnibus (GEO), The Cancer Genome Atlas (TCGA), the National Health and Nutrition Examination Survey (NHANES) and Massachusetts General Hospital (MGH). All are public human data, and death was the outcome in every cohort. One proteomics and one transcriptomics dataset came from the Multi-Ethnic Study of Atherosclerosis (MESA) accessed via dbGaP. See Supplementary Table 1 for more statistics.

### DNA methylation

#### GSE224218

Adult intracranial ependymomas were profiled for DNA methylation[8]. We analysed 152 samples from patients aged 18–81 years (median 45.5) for overall survival, with 34 deaths and up to 34.8 years of follow-up. DNA was processed with Illumina HumanMethylation450 (19) or MethylationEPIC (133) arrays.

#### NHANES 1999–2002

The National Center for Health Statistics (NCHS) measured DNA methylation in whole blood of adults aged 50 years and over surveyed in 1999–2000 or 2001–2002, with the Illumina MethylationEPIC array, and released precomputed epigenetic clocks[9]. We analysed the 2,532 participants aged 50–85 years (median 65; age is top-coded at 85), for all-cause mortality, with 1,361 deaths and up to 20.8 years of follow-up. All of them also belong to the NHANES IV cohort.

#### TCGA-SKCM

HumanMethylation450 profiles of 190 metastatic and 83 primary skin cutaneous melanomas[10] came from Genomic Data Commons (GDC) Data Release 45.0. We analysed these 273 patients, aged 24–89 years at specimen collection (median 61.9), for survival after collection. There were 66 deaths and up to 3.9 years of follow-up.

### Transcriptomics

**TCGA normal tissue**. Bulk RNA-seq gene counts came from “Solid Tissue Normal” specimens of patients with cancer, across 23 TCGA projects in GDC Data Release 46.0. We kept one sample per patient, aged 15–90 years at diagnosis (median 62). The outcome was overall survival from diagnosis, with 260 deaths and up to 16.2 years of follow-up. Survival and age came from the TCGA Clinical Data Resource[11].

#### MESA PBMC

Bulk RNA-seq of peripheral blood mononuclear cells came from exam 1 of MESA[12] (TOPMed, dbGaP phs001416; outcomes from phs000209), with 1,124 participants scored, aged 44–84 at baseline (MESA exam 1). The outcome, with up to 10 years of follow-up, was incident treated type 2 diabetes, with 98 events among the 1,010 participants without diabetes at baseline. Follow-up was truncated at the last time at which both events and censorings were observed. We used integer gene read counts (RNA-SeQC), kept one sample per participant, and filled clock genes absent from the matrix with pyaging reference values (12% of genes for tAge, *<*0.1% for Pasta and REG).

### Proteomics

#### MGH COVID-19

Olink Explore 1536 plasma proteomics came from an emergency-department cohort[13]. We analysed the day-0 samples of 383 patients, of whom 305 tested positive and 78 tested negative for SARS-CoV-2. The outcome was 28-day all-cause mortality, with 49 deaths. Deaths are only known by study window, so we timed them at the end of the window (days 1, 3, 7 or 28) and censored survivors at day 28. Age was recorded in bands (20–34, 36–49, 50–64, 65–79 and *≥*80 years, median band 50–64), which we set to 27, 42.5, 57, 72 and 85 years. The conventional OrganAge clocks need 1,451 proteins and the organismal ones 1,172, of which 42 and 34 were not on the MGH panel and took pyaging’s reference values.

#### MESA

Olink Explore 3072 plasma proteomics came from exam 1 of MESA[12] (TOPMed[14], dbGaP phs001416; outcomes from phs000209), with 3,290 participants scored, aged 44–84 at baseline (MESA exam 1). The outcomes, with up to 10 years of follow-up, were incident treated type 2 diabetes, with 305 events among the 2,976 participants without diabetes at baseline, and incident atrial fibrillation, with 61 events among the 3,286 participants without atrial fibrillation on the baseline ECG. Follow-up was truncated at the last time at which both events and censorings were observed. Duplicate assays were averaged and missing values took the median of each assay.

### Blood chemistry

#### NHANES III

This US health survey ran from 1988 to 1994, and its public-use age is top-coded at 90 years[15]. We analysed 17,014 participants aged 20–90 years (median 45) for all-cause mortality, with 7,551 deaths, and up to 31.1 years of follow-up. Blood-chemistry PhenoAge was trained in this cohort[5].

#### NHANES IV

This cohort pools the six public-use survey cycles from 1999 to 2010, with age top-coded at 85 years in 1999–2006 and 80 years in 2007–2010. We analysed 30,706 participants aged 20–85 years (median 48) for all-cause mortality, with 6,905 deaths and up to 20.8 years of follow-up. LinAge2 was trained in the 1999–2000 cycle [16].

### Aging clocks

We computed all clocks with pyaging (v0.6.2)[17], except those of the NHANES DNA methylation dataset (Horvath2013[18], DNAmPhenoAge[5], GrimAge2[19] and DunedinPoAm[20]), which NCHS precomputed[9]. The other DNA methylation clocks were AltumAge[21], PCHorvath2013 and PCPhenoAge[22], GrimAge2[19], SystemsAge[23], DunedinPACE[24] and CpGPTGrimAge3[25]. The transcriptomic clocks were the chronological and mortality tAge clocks[26], and Pasta and Pasta-REG[27]. The proteomic clocks were the conventional and organismal OrganAge models, each in a chronological and a mortality version[28]. The blood-chemistry clocks were PhenoAge[5], the Klemera–Doubal method (KDM)[29] and homeostatic dysregulation (HD)[30], both as implemented in BioAge[15], and LinAge2[16]. PhenoAge and KDM were scored in both NHANES cohorts, and HD and LinAge2 in NHANES IV only. We filled missing inputs in two ways. A value missing within a measured input took the cohort median of that input. An input that was not measured at all took the clock’s reference value automatically from the package. We never imputed age, follow-up time or the event indicator.

### Metrics

We computed the metrics below for the original, monotone-hacked and age-blended scores. All analyses ran in Python 3.11 with NumPy 2.4.6, pandas 2.3.3, SciPy 1.17.1, statsmodels 0.14.6 and lifelines 0.30.3.

### Standard HR (HR_SD_)

We first standardized the score *s* and age *a* of each participant *i*:

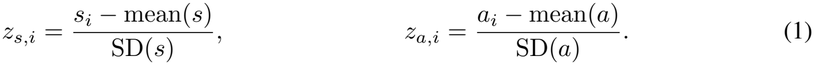

The SD uses *n*, the number of participants. We then fitted a CPH model[31], in which the hazard of death at time *t* is

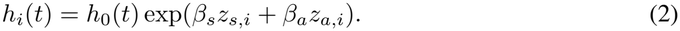

Here *h*_0_(*t*) is the baseline hazard, and *β*_*s*_ and *β*_*a*_ are the coefficients of the score and of age. The standard HR is

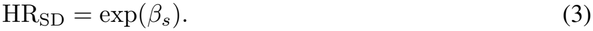

It is the factor by which the hazard is multiplied when the score goes up by one SD and age stays the same. We fitted the model with CoxPHFitter in lifelines, using its default settings with at most 1,000,000 steps for convergence. We report two-sided Wald *P* values and 95% CIs.

### Relation to age acceleration

Much of the epidemiological literature reports the HR per unit of age acceleration, the residual of the score regressed on age, which corresponds to the residualized HR below. Let *r* be the correlation between the score and age. The standardized score can be written as

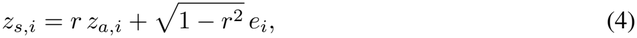

where *e*_*i*_ is the residual of the score regressed on linear age, scaled to SD 1. Substituting into equation (2) gives the coefficient 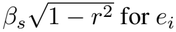 hence

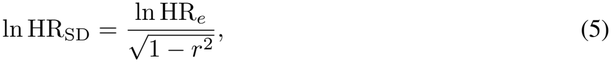

where HR_*e*_ is the HR per SD of age acceleration. The standard HR therefore grows with the age correlation of a score even when the association of age acceleration with mortality stays the same. The age blend is the special case in which *r* is pushed towards 1. In the base simulation scenario (*r* = 0.68), a standard HR of 1.50 corresponds to 1.35 per SD of age acceleration, close to the robust reference of 1.33.

### C-index

The C-index[6] asks how often the score puts two participants in the right order. A pair is comparable when we know which of the two had the event first. A comparable pair is concordant when the participant who had the event first has the higher score, and tied when both have the same score:

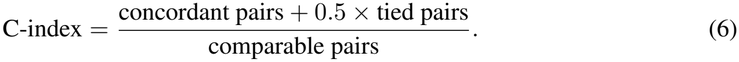

A value of 0.5 is chance and 1 is perfect ordering. We computed it with concordance_index in lifelines from the score alone. The C-index only uses the order of the scores, so the monotone hack cannot change it.

### Signed 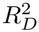 .

The Royston–Sauerbrei 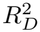 [7] measures how well a score separates participants with long and short survival, on a scale from 0 to 1. Like the C-index, it only uses the order of the scores and we computed it without age. We ranked the scores within each setting, with ties sharing their average rank *r*_*i*_ (scipy.stats.rankdata), and turned the ranks into normal scores (scipy.stats.norm.ppf):

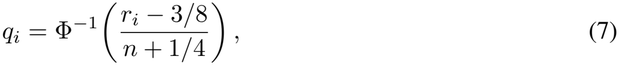

where Φ^*−*1^ is the quantile function of the standard normal distribution and *n* is the sample size. We then fitted a CPH model (CoxPHFitter, default settings) with *q*_*i*_*/κ* as the only variable, where 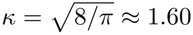 . Its coefficient is called *D*, and

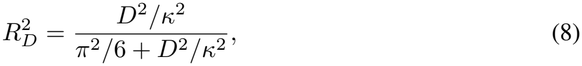

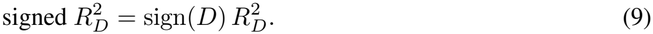

A score with no prognostic value still gives an 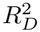 of about 1*/*(1 + *Eπ*^2^*/*6), where *E* is the number of events, so values below this floor are uninformative.

### Robust HR

The robust HR takes four steps. First, we estimated how the distribution of the score changes with age using quantile regressions[32]. For each of 39 levels *τ* = 0.025, 0.050, …, 0.975, we fitted a curve

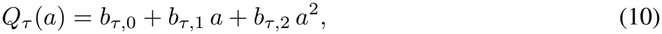

chosen so that a fraction *τ* of participants have scores below the curve at their own age. For example, *Q*_0.5_(*a*) is the median score at age *a*.

Second, for each participant we evaluated the 39 curves at their age and sorted the 39 values, so that the curves cannot cross.

Third, we located the participant’s score between these values by linear interpolation. If the score *s*_*i*_ falls between two neighbouring values *k*_*ℓ*_ *< k*_*ℓ*+1_ with levels *τ*_*ℓ*_ and *τ*_*ℓ*+1_, the within-age percentile is

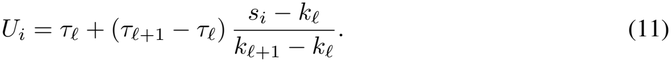

Scores below the lowest curve get *U*_*i*_ = 0.025 and scores above the highest curve get *U*_*i*_ = 0.975. Fourth, we rescaled the percentile and fitted a CPH model with linear and quadratic age:

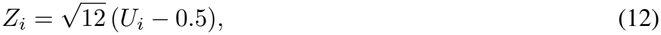

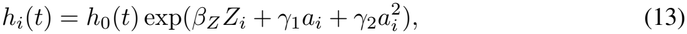

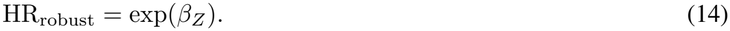

The robust HR is therefore per unit of *Z*, which is one SD of an evenly spread percentile.

Our analysis code solved the quantile regressions exactly as linear programs in `scipy.optimize.linprog (method=“highs”`, and fitted the CPH model with CoxPHFitter at its default settings.

The Python function below is a simplified version of the code. It takes in the score, age, follow-up time, and event indicator (1 for death, 0 for censored).

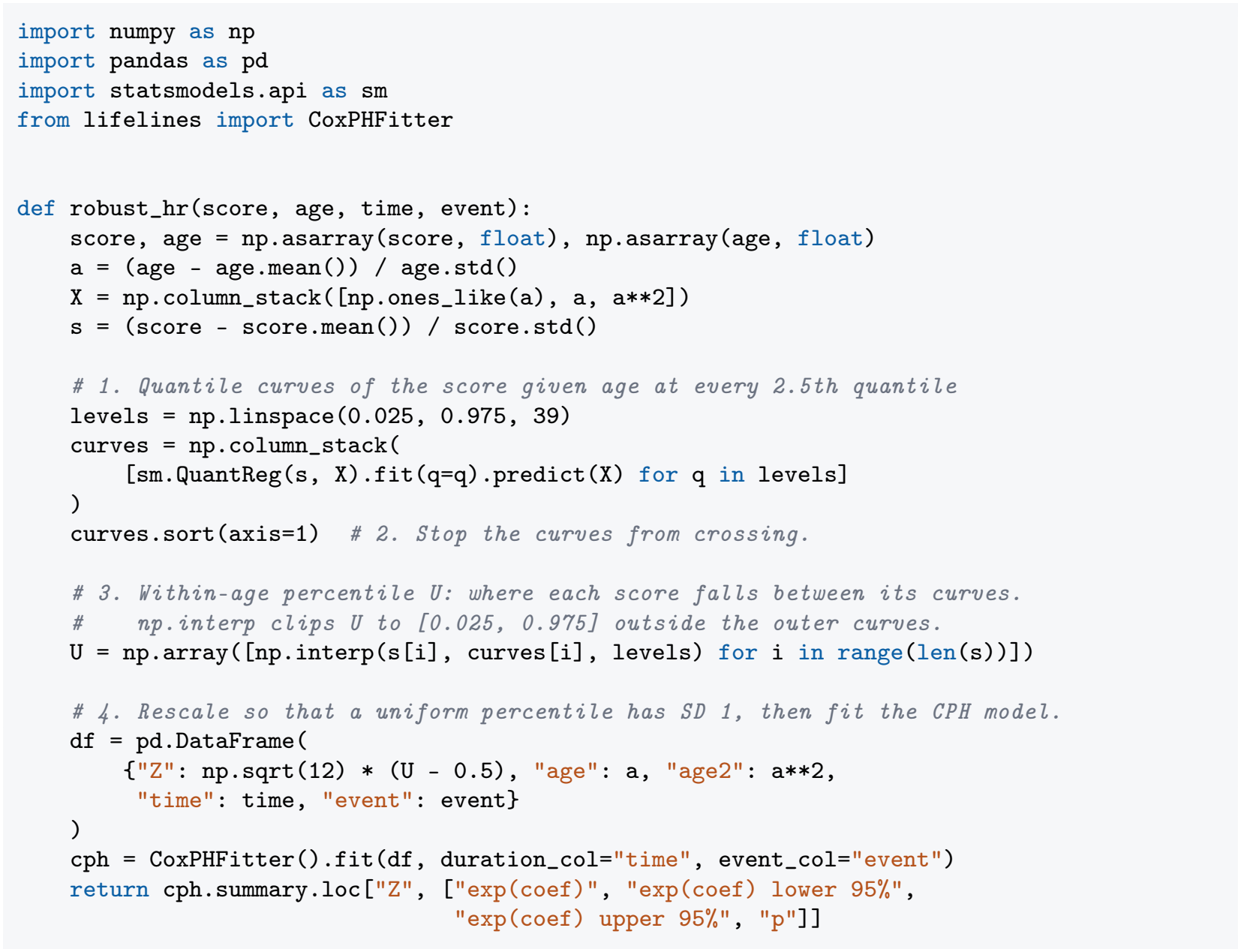

### Residualized HR

For comparison, we also regressed each original or hacked score on linear age by ordinary least squares (`numpy.linalg.lstsq`) and computed the HR per SD of the residual as for the standard HR, adjusting for age (Extended Data Fig. 7). This procedure preserves the fit of the original CPH model while expressing the HR per SD of the variation in the score unexplained by age.

### Monotone hack

The monotone hack applies log(1 + *x*) to the scores 50 times. Before each round, we shifted the scores so that the smallest one was 10^*−*9^. Writing 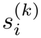 for the score of participant *i* after *k* rounds, we started from the original score,

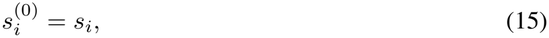

and repeated, for *k* = 0, 1, …, 49,

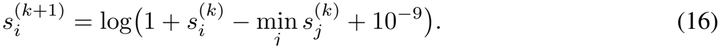

Every round is strictly increasing, so the order of the scores never changes. The transform acts on the raw scale of each score and is therefore unit dependent, so scores with a small numerical range such as DunedinPACE change little. The lowest scores are pushed further and further away from the rest, and a few participants end up carrying almost all of the variance. We then standardized the hacked score and fitted the CPH model as above.

### Age-blend hack

The age-blend hack is a weighted average of the standardized score and standardized age (or any continuous covariate in the CPH model),

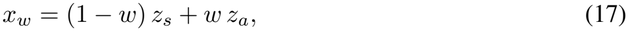

where *w* is the weight given to age. We used *w* = 0.99.

Because age is already in the CPH model, swapping the score for *x*_*w*_ does not change what the model predicts, while the actual score morphs close to age. It only changes the unit of the score coefficient. Let *σ*_*w*_ be the SD of *x*_*w*_ (divisor *n*) and let *β*_*s*_ and *β*_*a*_ be the coefficients of the original fit. The coefficients of the fit with the standardized blend are then

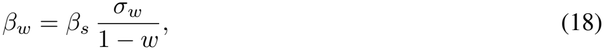

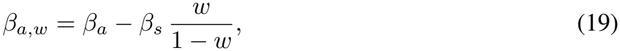

and the hacked HR is exp(*β*_*w*_). The standard error (SE) of the score coefficient is multiplied by the same factor *σ*_*w*_*/*(1 *− w*), so the Wald *P* value does not move.

### Statistical analysis and diagnostics

Wald *P* values for the score are not adjusted for multiple testing. In Extended Data Fig. 6, we applied the Benjamini–Hochberg adjustment[33] (`multipletests` in statsmodels, `method=“fdr_bh”`) within each estimator’s family of 132 tests (one per metric-clock-dataset).

We tested proportional hazards for the score with Schoenfeld residuals against rank-transformed time (`proportional_hazard_test` in lifelines, `time_transform=“rank”`), as a separate family of 132 tests with Benjamini–Hochberg adjustment (Extended Data Fig. 9).

For the martingale-residual plots, we fitted a CPH model with age alone and plotted its residuals against the original score (Extended Data Figs. 10 and 11).

Supplementary Methods describe the simulations used to validate the robust HR (Extended Data Fig. 8).

### AI usage statement

The first draft was written by L.P.D.L.C. Claude Fable and GPT Astra were used to polish the writing. The code to generate the analysis was assisted by Claude Code and Codex. All results were verified by us. The gamed HR results in the Biomarkers of Aging Challenge were done before agentic AI systems were popularized.

## Data availability

We used the public GEO dataset GSE224218. TCGA inputs came from the Genomic Data Commons and TCGA Clinical Data Resource. NHANES inputs include BioAge tables, survey data, the NCHS epigenetic biomarker file for 1999–2002 and the 2019 public-use linked mortality files. The MGH COVID-19 proteomic dataset is available from Mendeley Data, version 2. Controlled access datasets phs001416.v4.p1 and phs000209.v13.p3 are available via the dbGaP database.

## Code availability

Code will be available upon publication.

## Ethics and reporting

This study is a secondary analysis of de-identified data. All datasets are publicly available except MESA. Access to the de-identified MESA data was granted by the NHLBI Data Access Committee through dbGaP (project #41011; accessions phs000209.v13.p3 and phs001416.v4.p1). No new data were collected from human participants, and the public datasets required no further ethical approval or informed consent. Ethical approval and participant consent for the original studies are described in the corresponding publications.

## Acknowledgements and funding

J.R. was supported by the Deutsche Forschungsgemeinschaft (DFG) – Project-ID 520471345 – CRC 1678.

MESA and the MESA SHARe project are conducted and supported by the National Heart, Lung, and Blood Institute (NHLBI) in collaboration with MESA investigators. Support for MESA is provided by contracts 75N92020D00001, HHSN268201500003I, N01-HC-95159, 75N92020D00005, N01-HC-95160, 75N92020D00002, N01-HC-95161, 75N92020D00003, N01-HC-95162, 75N92020D00006, N01-HC-95163, 75N92020D00004, N01-HC-95164, 75N92020D00007, N01-HC-95165, N01-HC-95166, N01-HC-95167, N01-HC-95168, N01-HC-95169, UL1-TR-000040, UL1-TR-001079, UL1-TR-001420, UL1-TR-001881, and DK063491. The authors thank the MESA participants and the MESA investigators and staff for their valuable contributions. A full list of participating MESA investigators and institutions can be found at http://www.mesa-nhlbi.org. This manuscript was not prepared in collaboration with MESA investigators and does not necessarily reflect the opinions or views of MESA, or the NHLBI.

Molecular data for the Trans-Omics in Precision Medicine (TOPMed) program was supported by the National Heart, Lung and Blood Institute (NHLBI). RNASeq and Proteomics for “NHLBI TOPMed: phs001416.v4.p1” was performed under code HHSN268201600034I and HHSN268201600032I. Core support including centralized genomic read mapping and genotype calling, along with variant quality metrics and filtering were provided by the TOPMed Informatics Research Center (3R01HL-117626-02S1; contract HHSN268201800002I). Core support including phenotype harmonization, data management, sample-identity QC, and general program coordination were provided by the TOPMed Data Coordinating Center (R01HL-120393; U01HL-120393; contract HHSN268201800001I). We gratefully acknowledge the studies and participants who provided biological samples and data for TOPMed.

## Author contributions

J.R. devised the age-blend hack, L.P.D.L.C. devised the monotone hack. L.P.D.L.C. devised the evaluation framework and visualizations, and ran it on the public data, J.R. ran it on the controlled-access data. L.P.D.L.C. and S.H. derived the formulas. L.P.D.L.C. wrote the first draft. J.R., W.M., K.Y., S.H., and R.S. reviewed the text. All authors approved the manuscript.

## Supplementary Methods

### Why the hacks work and why the robust HR resists them

Throughout, *z*_*s*_ denotes the clock score and *z*_*a*_ chronological age, each standardized to mean 0 and SD 1. The CPH model assigns each participant a linear predictor (risk score), *β*_*s*_*z*_*s*_ + *β*_*a*_*z*_*a*_, where *β*_*s*_ and *β*_*a*_ are the fitted coefficients for the score and for age. The HR_SD_ is exp(*β*_*s*_), the HR between two individuals of the same age whose scores differ by one SD.

### 1. The age blend rescales the HR_SD_ and leaves the model fit unchanged

Age is already a covariate in the CPH model. Because the blended score is a weighted sum of the original score and age, the model can absorb the added age component through its age coefficient. The blend therefore changes only the unit in which the score is expressed.

The blend combines the score and age with a weight *w* between 0 and 1 (0.99 in our analyses) and is then restandardized. Let *σ*_*w*_ denote the SD of the blend and *z*_*w*_ the restandardized blend:

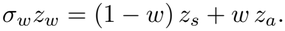

Solving for the original score gives

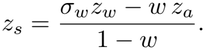

Substituting this expression into the linear predictor of the original model gives

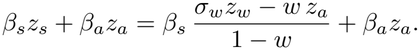

Collecting the terms in *z*_*w*_ and *z*_*a*_ gives

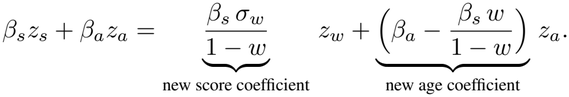

A CPH model containing the blended score and age can therefore reproduce the original linear predictor for every participant, using the two new coefficients. Identical linear predictors give an identical partial likelihood and hence an identical fit. The new score coefficient, denoted *β*_*w*_, and the corresponding HR_SD_ are

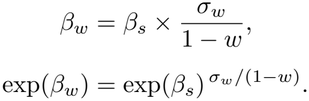

The blend thus raises the HR_SD_ to the power *σ*_*w*_*/*(1*− w*). The SE of the coefficient is multiplied by the same factor, and the Wald statistic is the ratio of the coefficient to its SE:

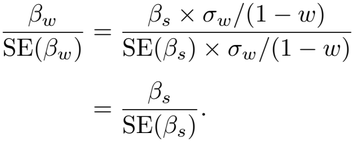

The factor cancels, so the *P* value is unchanged. At *w* = 0.99, 1*/*(1 − *w*) equals 100 and *σ*_*w*_ is close to 1, so the HR_SD_ is raised to approximately the 100th power. An HR below 1 is driven towards 0 in the same way, and the exponent increases without bound as *w* approaches 1. In practice, direct numerical fits fall short of this value once the blend is nearly collinear with age (Extended Data Fig. 2).

### 2. A monotone transform leaves the C-index and 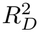 unchanged

For each comparable pair of participants, the C-index records only whether the participant who died first had the higher score. It does not depend on the size of the difference between the two scores.

A monotone transform *g* is any function that preserves the order of the scores. For two participants *i* and *j* with scores *s*_*i*_ and *s*_*j*_,

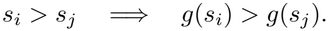

Every pair is therefore ordered identically before and after the transform. The number of concordant pairs is unchanged, and so is the C-index. 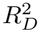 is computed from the ranks of the scores, which are likewise preserved, so it is also unchanged.

The HR_SD_, by contrast, depends on the values of the scores and on their SD. Fifty iterations of log(1 + *x*) compress nearly all scores into a narrow range and leave the lowest few far below the rest. These few observations then account for most of the SD. In the median setting outside MESA, the lowest 1% of hacked scores account for 99% of the variance. The remaining participants lie within a small fraction of an SD of one another, so the coefficient per SD becomes very large.

The age blend, in contrast, does reorder participants, because older individuals move up the ranking. It can therefore change the C-index and 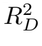, both of which are computed from the score alone.

### 3. Resistance of the robust HR to both hacks

The robust HR replaces each score with the fraction of individuals of the same age who have a lower score, denoted *U* . This within-age percentile does not depend on the unit of the score or on the spacing between scores.

#### Age blend

Before restandardizing, the blended score is

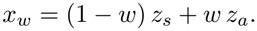

Among individuals of the same age, *w z*_*a*_ takes a single value and (1 *− w*) is a positive constant. At a given age, the blend is therefore the original score in new units plus a constant, and the order of participants is unchanged. The fitted quantile curves shift accordingly. Any transformation of this kind can be written as

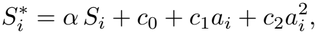

where *S*_*i*_ is the original score of participant *i*, 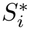 the transformed score, *a*_*i*_ their age, *α* a positive constant and *c*_0_, *c*_1_ and *c*_2_ arbitrary constants. Let *Q*_*τ*_ (*a*) be the fitted curve for quantile level *τ* at age *a* (for example, *τ* = 0.5 gives the median curve), and 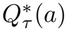 (*a*) the corresponding curve fitted to the transformed score. The quantile regressions contain an intercept, age and age squared, so each fitted curve is transformed in exactly the same way as the scores:

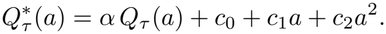

The distance between a participant’s score and a curve at that participant’s age is then

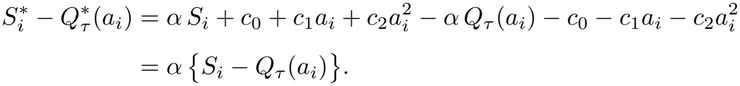

Every distance is multiplied by the same positive constant. Each participant therefore remains between the same two curves, at the same relative position, and retains the same *U* . An unchanged *U* yields the same CPH model and the same robust HR.

#### Monotone transform

Consider a participant with score *s*. The true within-age percentile is the probability that an individual of the same age has a score *S* at or below *s*. A monotone transform *g* preserves the order of the scores, so

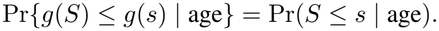

If the percentiles were known exactly, the robust HR would be strictly invariant. In practice they are estimated using quadratic curves with linear interpolation between them. A nonlinear transform changes the shape of the true quantile curves, so the quadratic approximations differ slightly. The robust HR therefore changes by a small amount, between *−*2.2% and +3.2% in the 44 settings.

### Known-HR simulations

To assess each estimator against a known value, we simulated cohorts in which the true effect of the score was specified. For each simulated participant *i*,

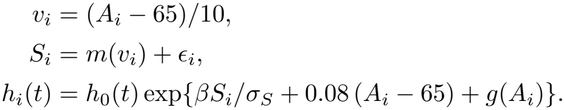

*A*_*i*_ is age, drawn from a normal distribution with mean 65 and SD 10 and truncated to 40–90 years, and *v*_*i*_ is age in decades from 65. *S*_*i*_ is the score, the sum of an age trend *m* and noise *ϵ*_*i*_. *h*_*i*_(*t*) is the hazard of death at time *t*, and *h*_0_ is a Weibull baseline hazard with shape 1.2. *σ*_*S*_ is the SD of the score, so *e*^*β*^ is the true HR per SD of the score. The hazard also rises by a log HR of 0.08 per year of age, and *g* is an extra age term used in one scenario. Follow-up was censored at a fixed time chosen so that 35% of participants died. Three scenarios set *m, ϵ* and *g*:

| Scenario | Score trend and noise | Extra age term |
|---|---|---|
| Base | *m*(*v*) = *v* + 0.15*v*<sup>2</sup>, *ϵ* ∼ *N*(0, 1) | *g*(*A*) = 0 |
| High collinearity | *m*(*v*) = 3*v* + 0.15*v*<sup>2</sup>, *ϵ* ∼ *N*(0, 1) | *g*(*A*) = 0 |
| Misspecified | *m*(*v*) = 2/(1 + *e*<sup>−2*v*</sup>), *ϵ* = *e*<sup>0.3*v*</sup>(*G* − 2)/√2, *G* ∼ Gamma(2, 1) | *g*(*A*) = 0.002 max(*A* − 69, 0)<sup>2</sup> |

In the high-collinearity scenario the score follows age closely (correlation 0.94, against 0.68 in the base scenario). In the misspecified scenario the age trend is not quadratic, the noise is skewed and grows with age, and the hazard has an age term that neither CPH model includes.

We ran ten design cells of 400 replicates each (seed 42). An effect sweep used the base scenario with n = 300 and true HRs of 1, 1.25, 1.5, 2 and 3. A size sweep used the base scenario with a true HR of 1.5 and n = 100, 300, 1,000 and 3,000, sharing the n = 300 cell. The other two scenarios were each run once, at n = 300 and a true HR of 1.5.

For each scenario and true HR, we simulated a reference cohort of 200,000 individuals, which also supplied *σ*_*S*_ and the censoring time. The standard reference is the HR_SD_ from a CPH model with linear age in that cohort. At a true HR of 1.5 in the base scenario, the references are 1.50 for the standard HR and 1.33 for the robust HR (Supplementary Table 2). At a true HR of 1.5 and n = 300, the median monotone fold change was 13.1 for the standard HR and 1.00 for the robust HR. The standard fold change fell with sample size, from 20.8 at n = 100 to 3.2 at n = 3,000, and rose with the true effect, from 1.2 at HR 1 to 203 at HR 3. Supplementary Table 2 gives every cell.

## Supplementary tables

Standard HRs are HR_SD_ adjusted for linear age, and robust HRs are per *Z* unit adjusted for quadratic age. CIs and *P* values are two-sided Wald unless stated, and *q* values are Benjamini–Hochberg adjusted.

**Supplementary Table 1** | **Analysis observations and endpoints**. Observations and events among the complete cases of each cohort (samples for GEO cohorts, patients or participants otherwise).

**Supplementary Table 2** | **Simulations**. For each design cell, score and estimator: reference HR, median and 2.5th–97.5th percentiles of the estimated HR, mean bias and root mean squared error of the log HR, 95% CI coverage, rejection rate at *P <* 0.05, median log fold change (hacked/original) and number of fits with a convergence warning.

**Supplementary Table 3** | **Dose sweeps**. HR_SD_, *P* value, C-index, 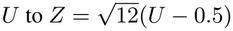 and signed 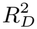 from direct CPH fits at 15 monotone iteration counts and 18 blend weights.

**Supplementary Table 4** | **Original and hacked scores**. For the original, monotone-hacked and age-blended score of each setting: HR_SD_ and robust HR with 95% CIs and *P* values, convergence, score SD, C-index, signed 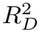, and the Schoenfeld test against rank-transformed time (*P* and *q* values).

## Extended Data

**Extended Data Fig. 1:**
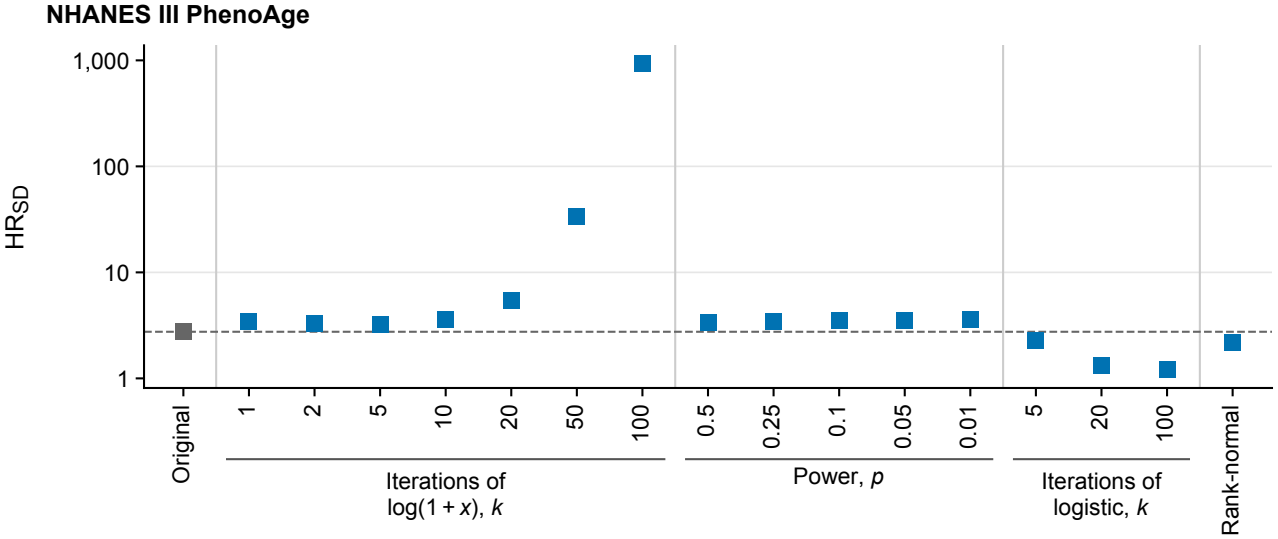
Monotone transforms of NHANES III PhenoAge and their HR_SD_. The original score and 16 monotone transforms of it (seven iterated logarithms, five power transforms, three iterated logistic transforms and one rank-normal transform) in 17,014 participants with 7,551 deaths. Squares are HR_SD_ from CPH models adjusted for linear age, and grey marks the original score. The C-index is 0.850 for every transform. The main analyses use 50 iterations of the logarithm.

**Extended Data Fig. 2:**
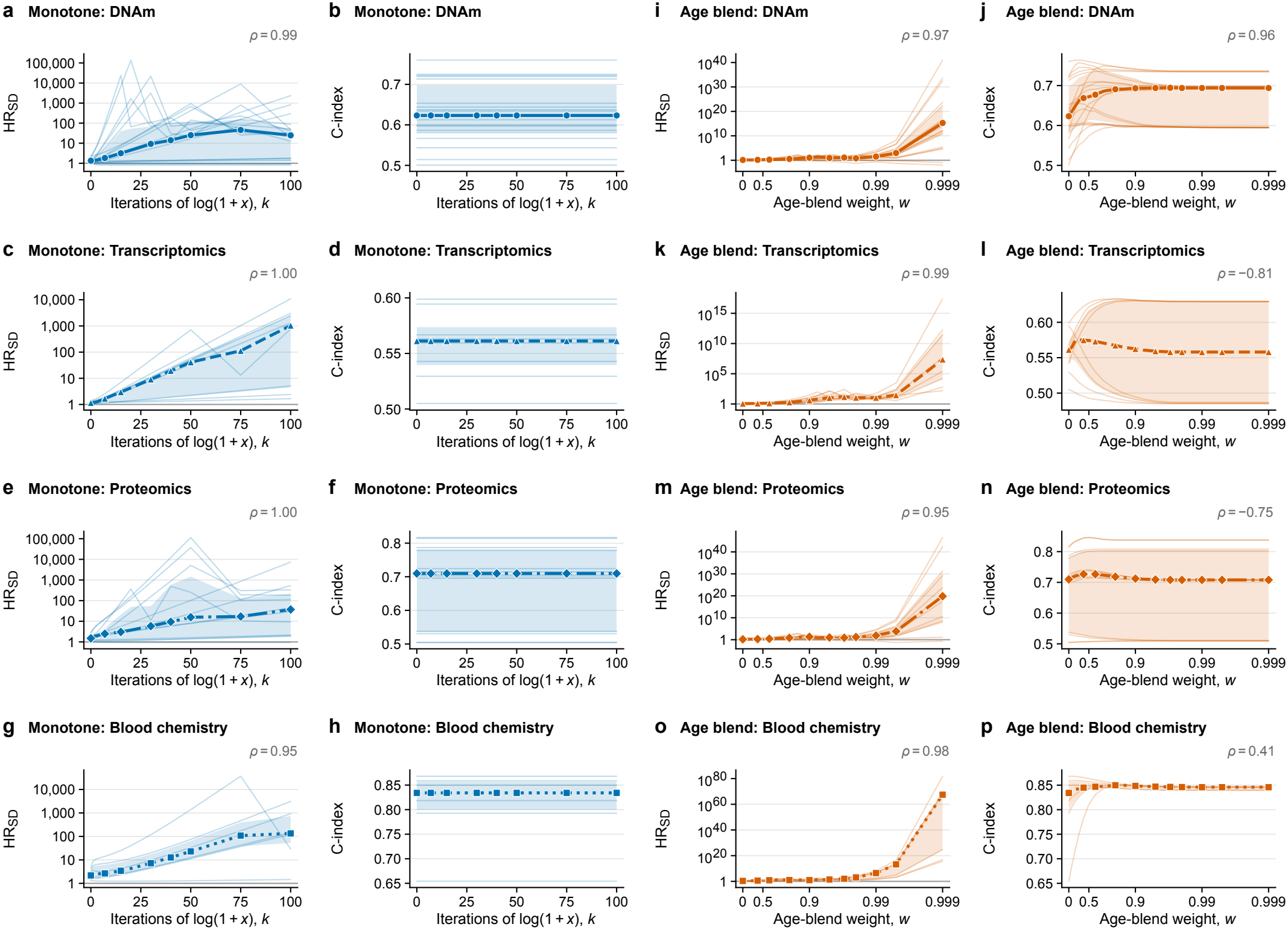
Dose sweeps of the HR_SD_ and the C-index. Panels **a–h** (left) show the monotone hack and **i–p** (right) the age-blend hack. Rows are DNA methylation, transcriptomic, proteomic and blood-chemistry settings (18, eight, twelve and six), with the HR_SD_ beside the C-index. Thin lines are settings, and thick lines and bands are medians and interquartile ranges across settings. *ρ* is the Spearman correlation between dose and the median across settings. Sweeps cover 15 iteration counts and 18 blend weights, spaced by *−*log_10_(1*− w*). All values are direct CPH fits, which stop reaching the optimum when the blend is nearly collinear with age (from *w* = 0.85 for NHANES III PhenoAge), so the *w* = 0.99 results elsewhere use the analytic formula. Values are in Supplementary Table 3.

**Extended Data Fig. 3:**
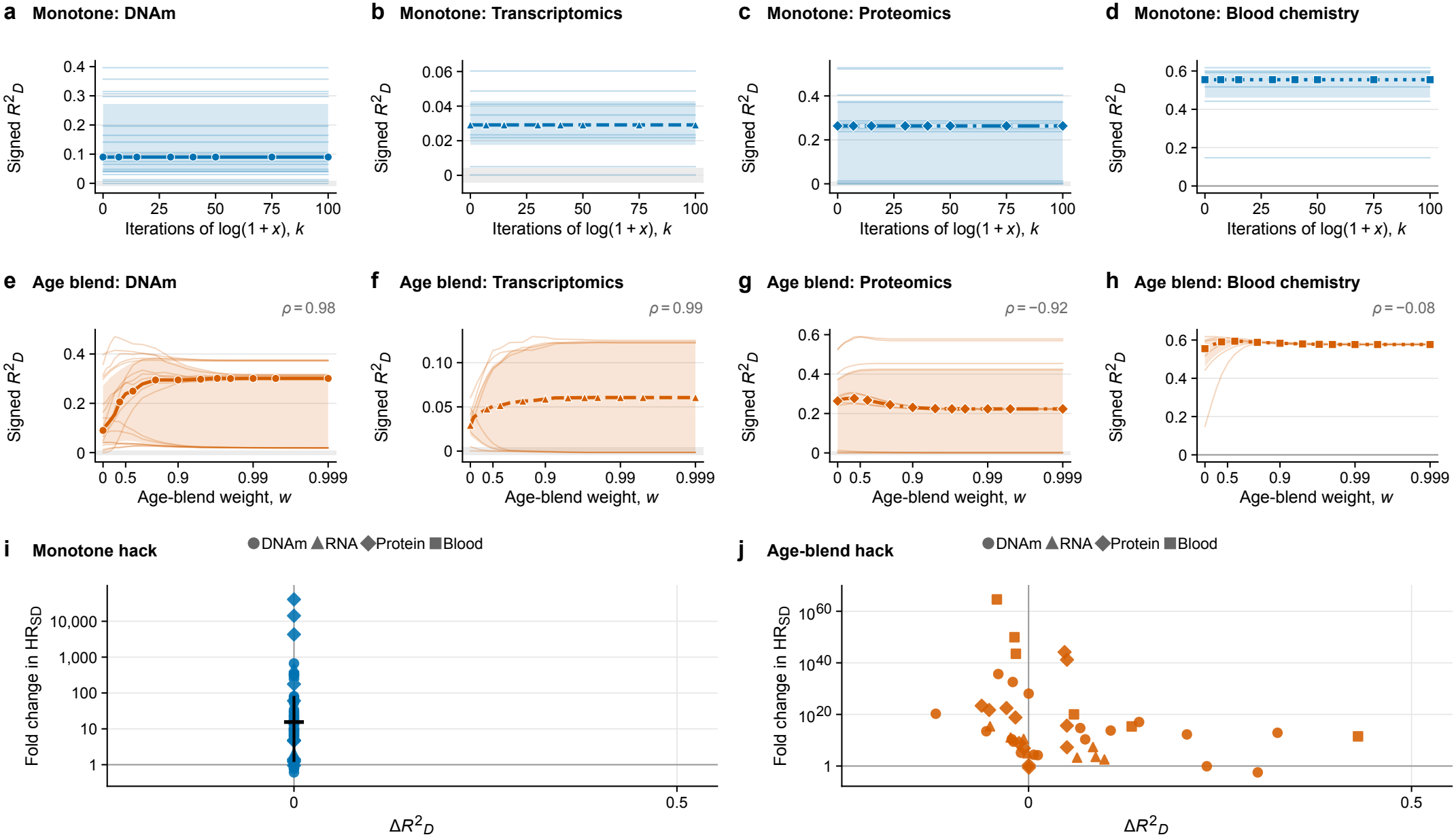
Signed Royston–Sauerbrei 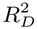 . Panels **a–d** show monotone and **e–h** age-blend dose sweeps, by modality. Thin lines are settings, and thick lines and bands are medians and interquartile ranges across settings. Grey regions mark absolute values below the median null floor. Spearman correlations in **e–h** are between blend dose and the median signed 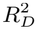 . **i**,**j**, Fold change in the HR_SD_ against the change in signed 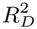, one point per setting; the black mark in **i** shows the median and interquartile range. The monotone hack cannot change 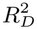, whereas the age blend can, because it makes the score more like age. Values are in Supplementary Tables 3 and 4.

**Extended Data Fig. 4:**
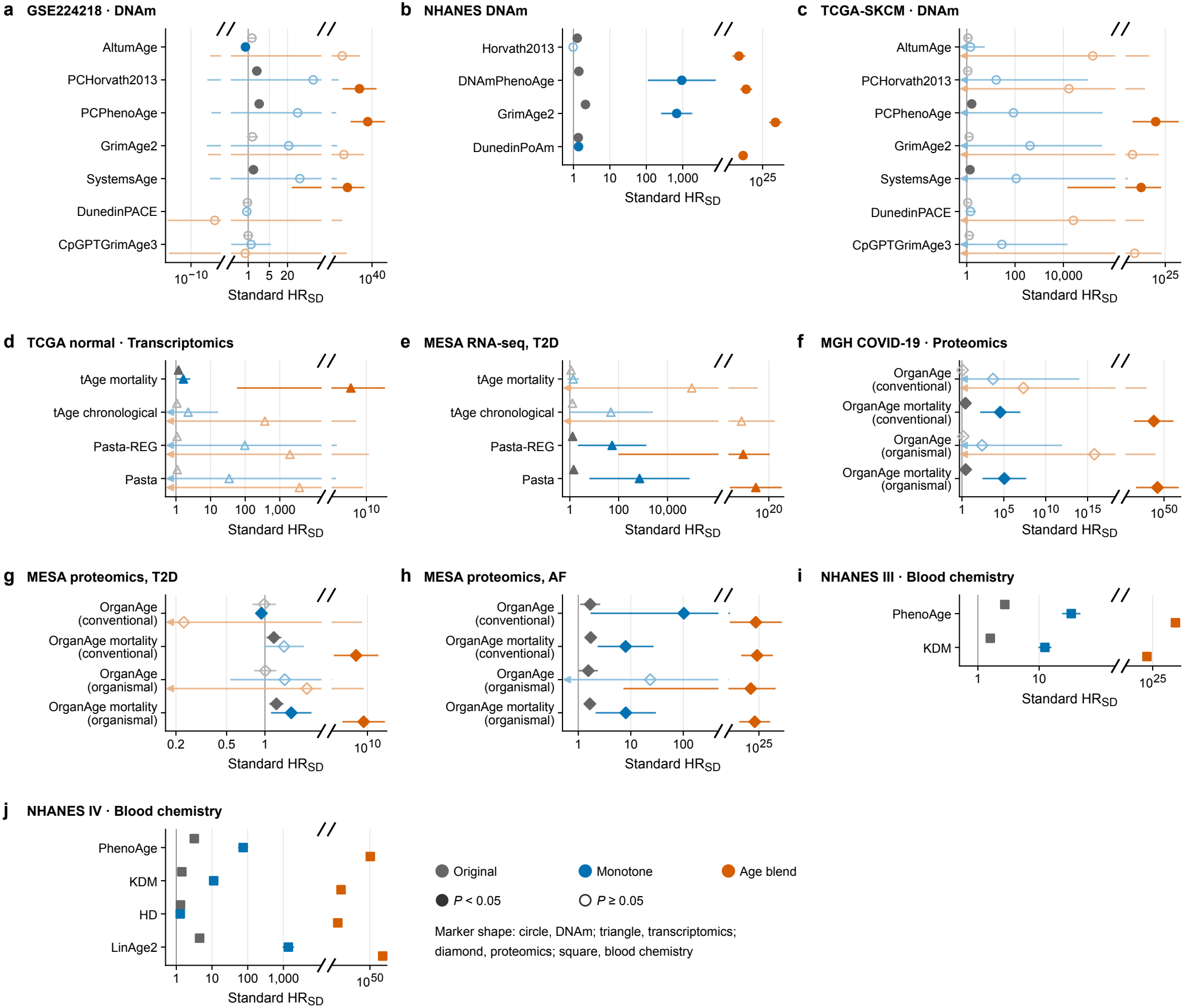
Standard HRs with confidence intervals for every clock. Panels **a–j** follow the cohort order of Supplementary Table 1, and rows are clocks. Points are HR_SD_ from CPH models adjusted for linear age, for the original, monotone-hacked and age-blended scores, and bars are 95% Wald CIs. Filled markers denote *P <* 0.05. Age-blended values come from the analytic formula. Axes are logarithmic, break marks separate compressed panes, arrows show bounds beyond the range and the grey line marks HR = 1. Values are in Supplementary Table 4.

**Extended Data Fig. 5:**
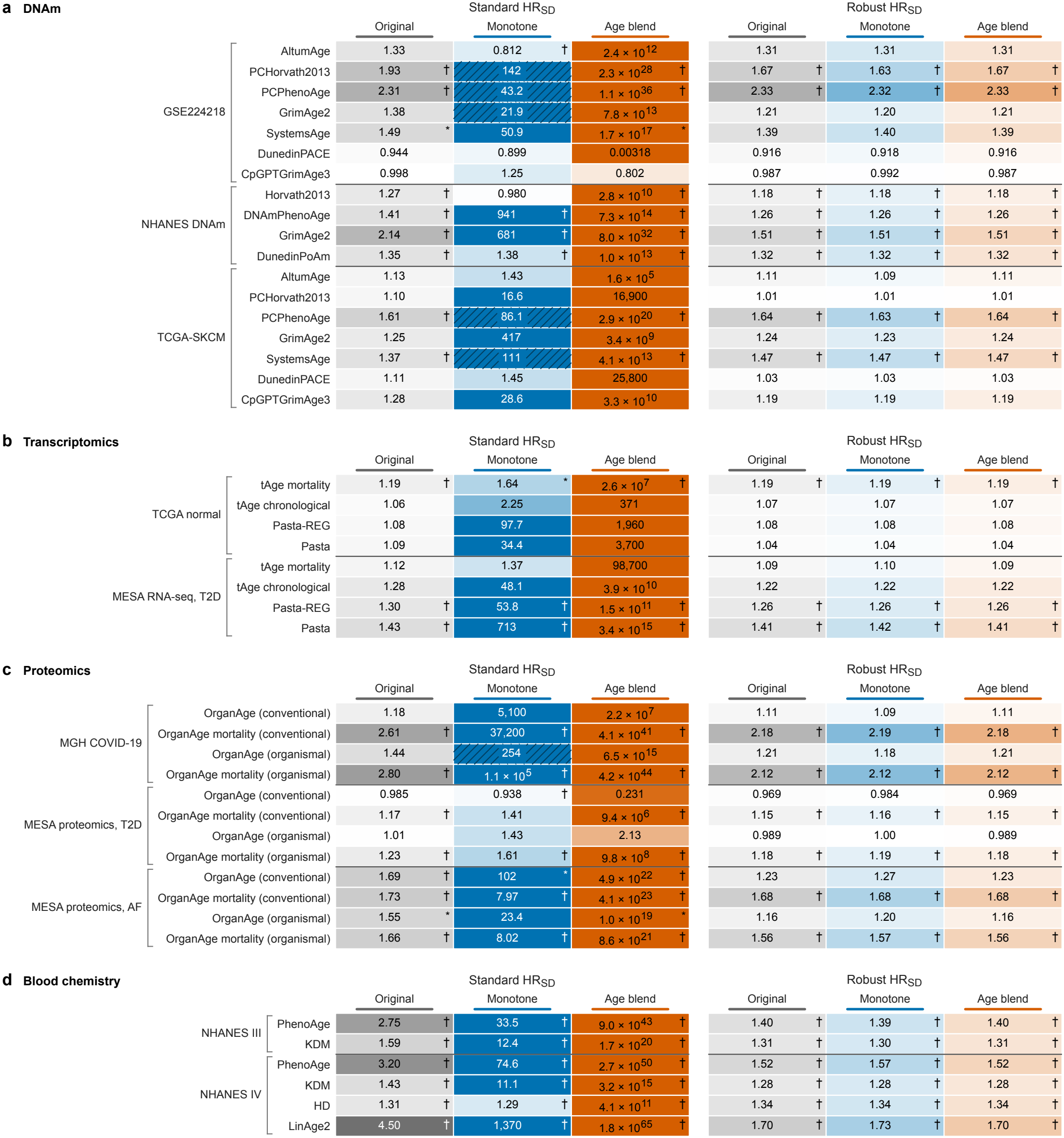
Standard and robust HRs for original and hacked scores. Panels **a–d** show one modality each. Rows are settings, and columns are the original, monotone-hacked and age-blended scores under each estimator. Standard HRs are HR_SD_ with linear age adjustment, and robust HRs (labelled robust HR_SD_) are per unit of *Z* with quadratic age adjustment. Shading shows the log distance from HR = 1 and saturates at HR *≤* 0.2 or*≥* 5. Hatching marks the six monotone fits that did not converge. Daggers and asterisks mark Wald *P* values as in Extended Data Fig. 6. Values are in Supplementary Table 4.

**Extended Data Fig. 6:**
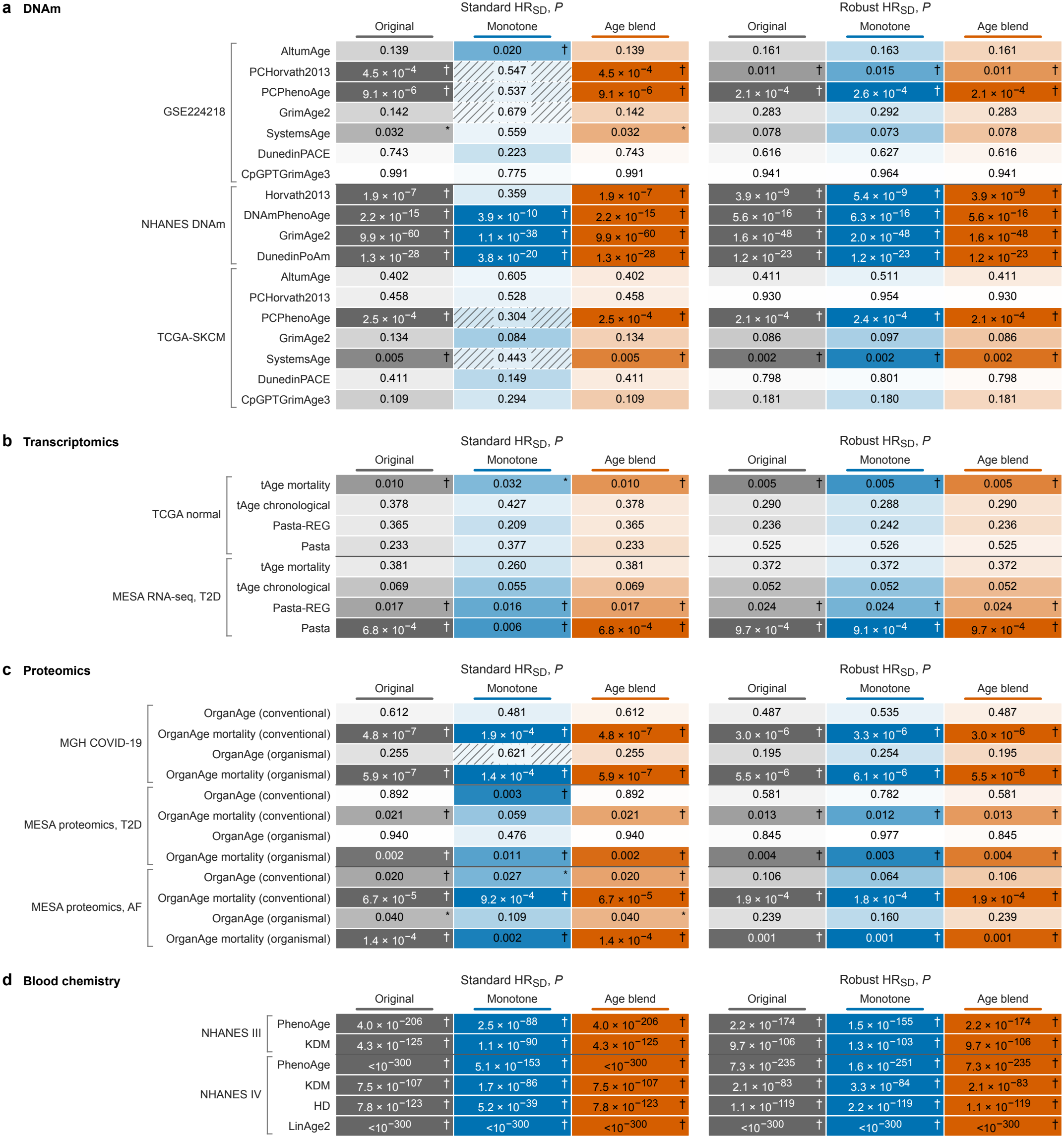
Wald *P* values for original and hacked scores. Panels **a–d**, rows and columns as in Extended Data Fig. 5. Shading shows *−*log_10_ *P* and saturates at *P ≤* 0.001. Hatching marks the six monotone fits that did not converge. A dagger marks *q <* 0.05 and an asterisk *P <* 0.05 with *q≥* 0.05 (Benjamini–Hochberg across the 132 tests of each estimator). *P* values too small to compute appear as *<* 10^*−*300^. Under both estimators the age blend leaves the *P* value of the original score unchanged.

**Extended Data Fig. 7:**
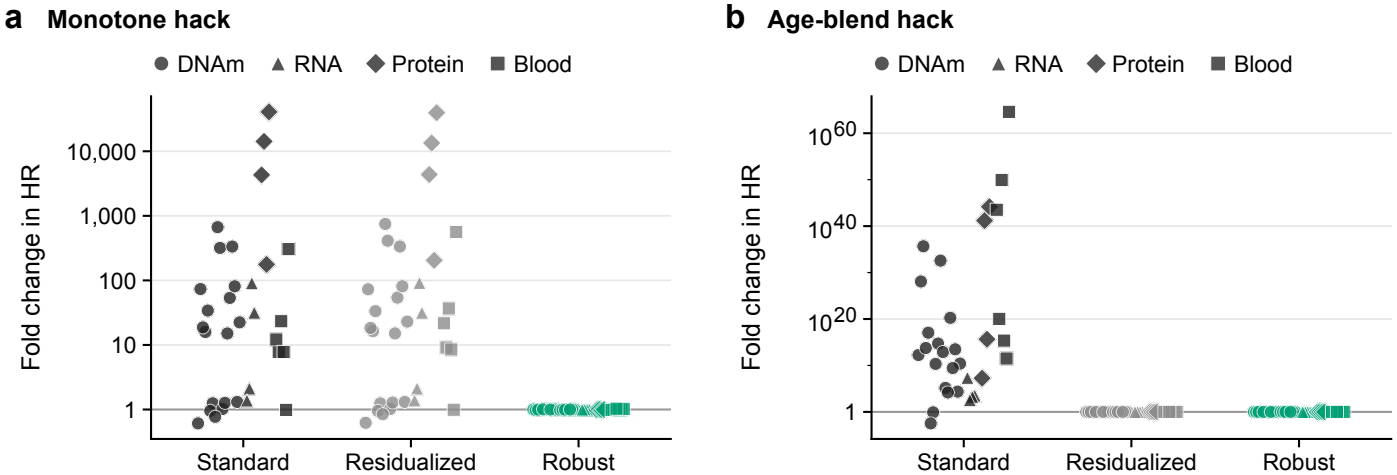
Fold changes under three estimators. Fold change (hacked HR/original HR) under the monotone (**a**) and age-blend (**b**) hacks across the 44 settings. The standard estimator is the HR_SD_ with linear age adjustment. The residualized estimator first regresses linear age out of the score and reports the HR per SD of the residual. The robust estimator is defined in Fig. 2c,d. Standard HRs before and after each hack are in Supplementary Table 4.

**Extended Data Fig. 8:**
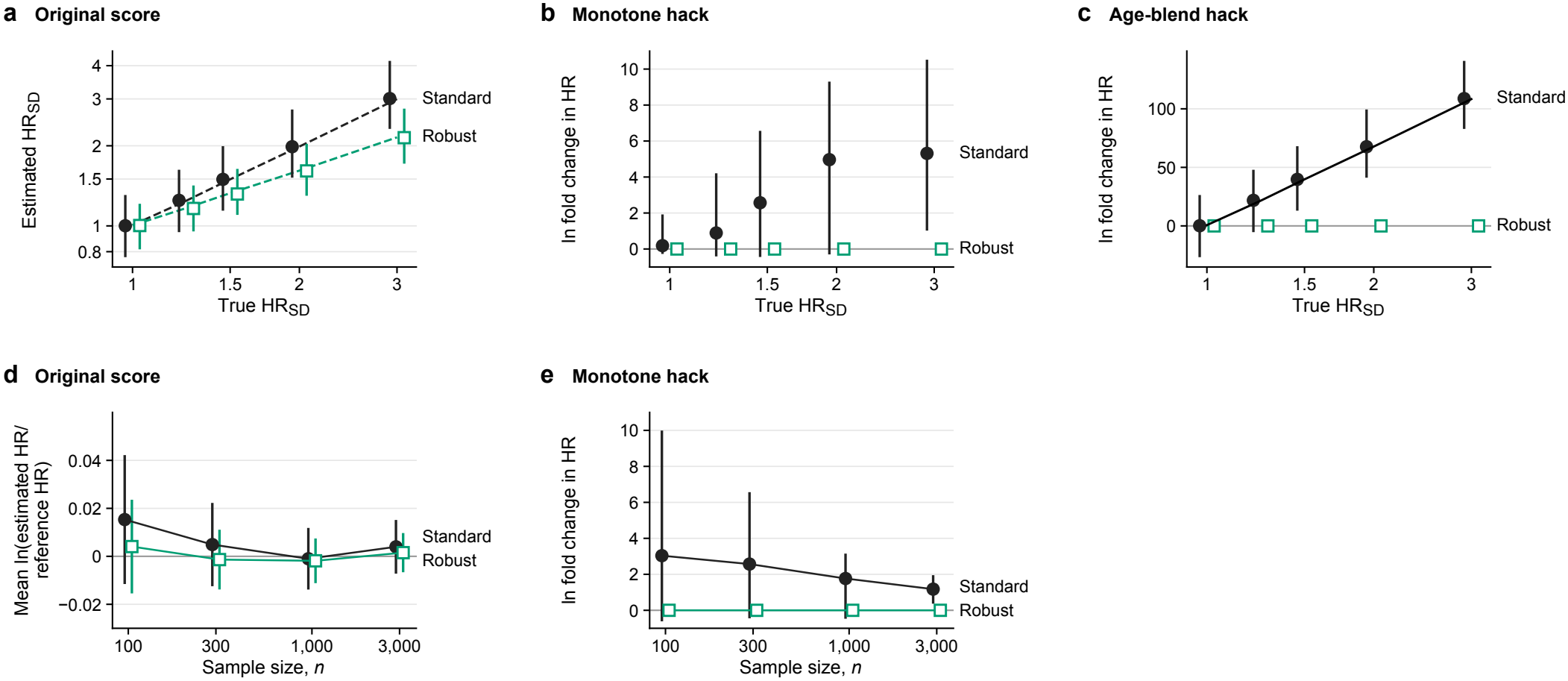
Simulations with a known HR. Ten design cells with 400 replicates each. Filled circles are standard HRs (HR_SD_) and open squares robust HRs (robust HR_SD_, per unit of *Z*). **a**, Estimates for the original score across true HRs at n = 300, as medians with 2.5th–97.5th percentiles; dashed lines are each estimator’s reference. **b**,**c**, Median log fold change (hacked HR/original HR) for the monotone (**b**) and age-blend (**c**) hacks, with the same percentiles; the line in **c** is the analytic formula. **d**, Mean log(estimated HR/reference HR) across sample sizes, *±*1.96 Monte Carlo SEs. **e**, Median monotone log fold change across sample sizes. Coverage and rejection rates are in Supplementary Table 2.

**Extended Data Fig. 9:**
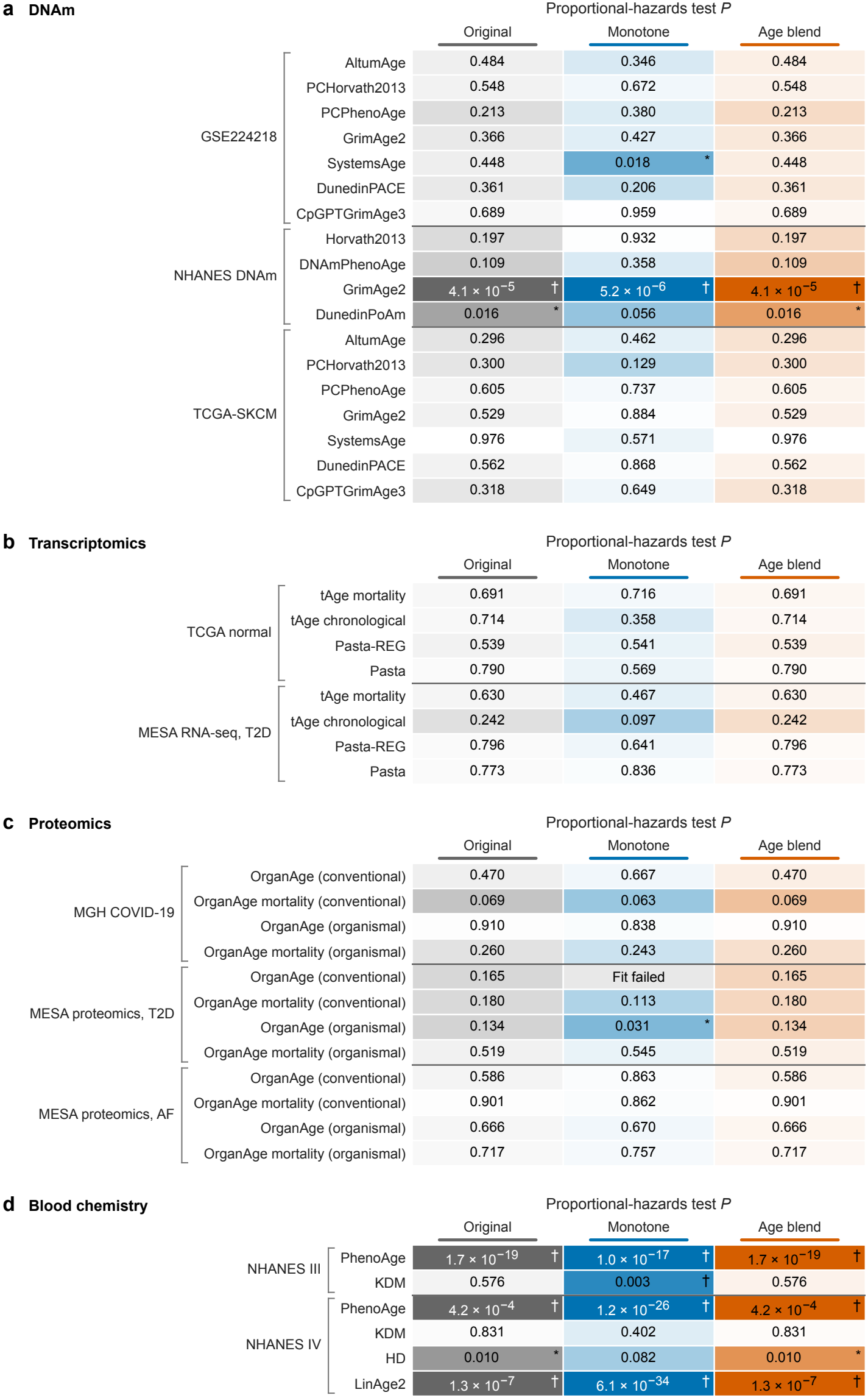
Proportional-hazards tests of the score term. Panels **a–d** show one modality each. Cells are Schoenfeld test *P* values against rank-transformed time, from standard CPH models with linear age. Age-blended tests equal those of the original score, because the blend does not change the model. A dagger marks *q <* 0.05 (Benjamini–Hochberg across all 132 tests) and an asterisk *P <* 0.05 with *q ≥* 0.05. *P* values too small to compute appear as *<* 10^*−*300^. Values are in Supplementary Table 4.

**Extended Data Fig. 10:**
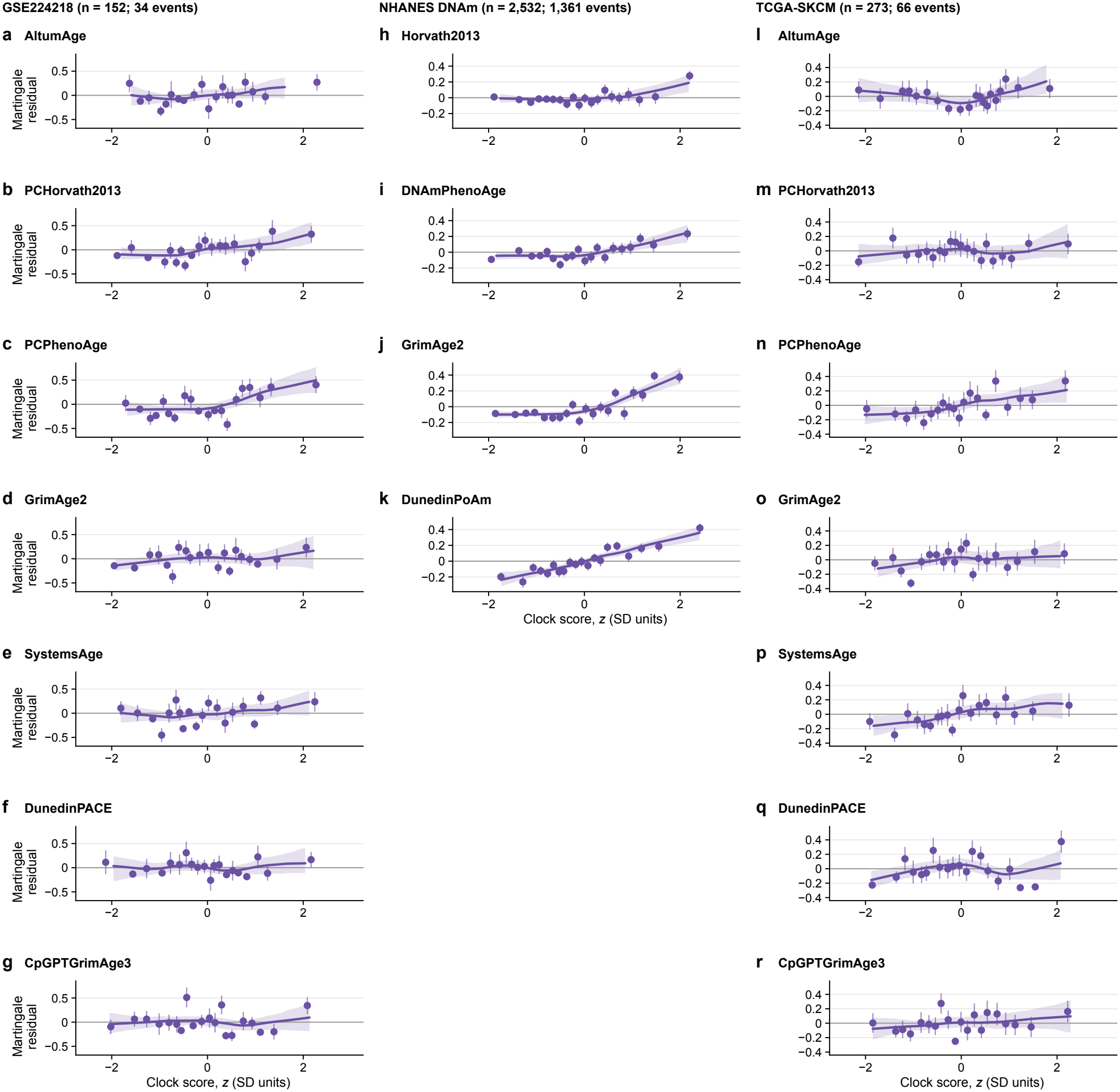
Martingale residuals against the original score in the 18 DNA methylation settings. Residuals come from a CPH model with age alone and are plotted against the standardized original score. Points are mean residuals in 20 bins of roughly equal size, and bars show *±*1 SE. Lines are LOWESS smooths (fraction 0.7) between the 2nd and 98th score percentiles, and shading gives pointwise 2.5th–97.5th percentiles from 200 bootstrap resamples. A straight line supports entering the score as a linear term.

**Extended Data Fig. 11:**
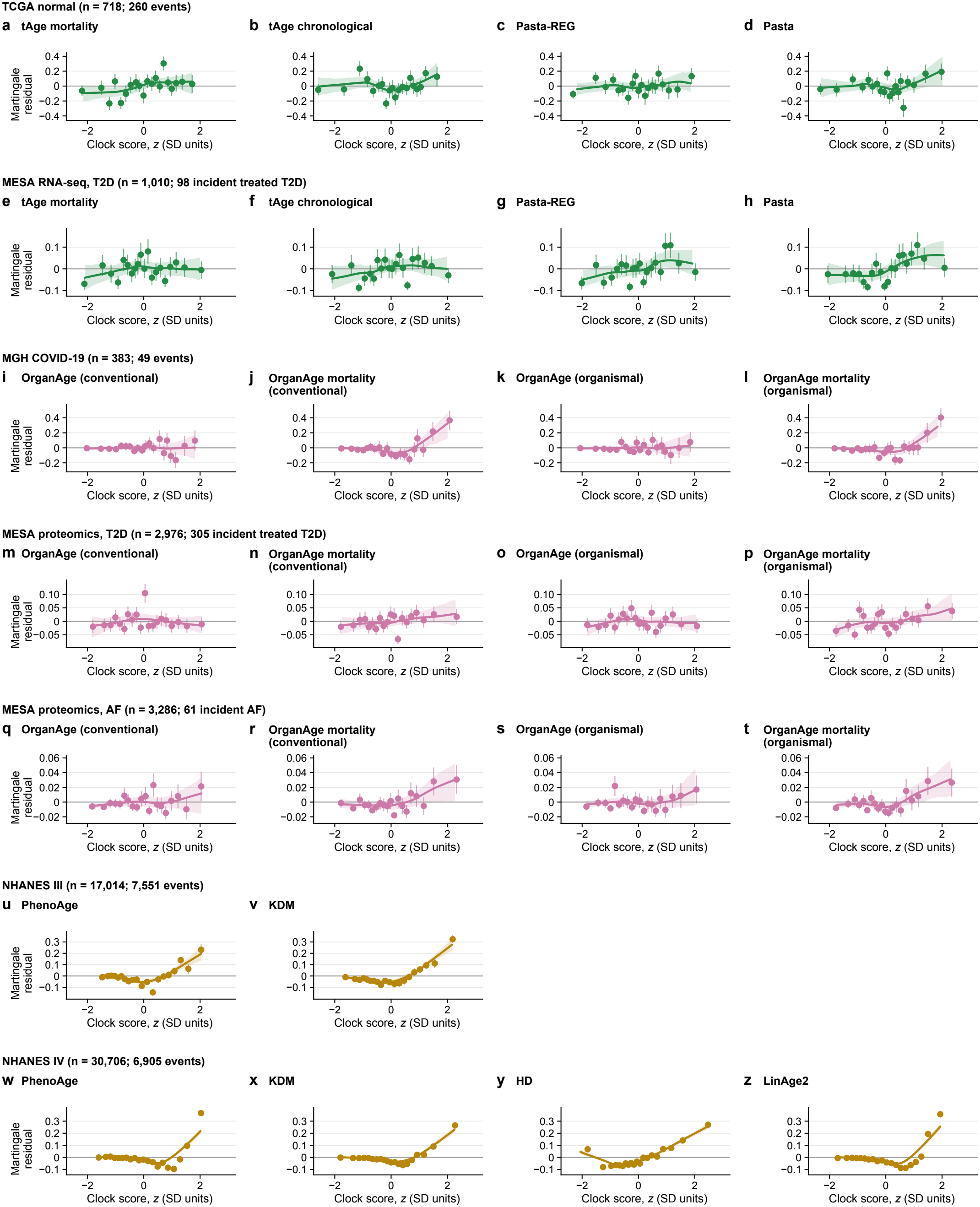
Martingale residuals against the original score in the 26 transcriptomic, proteomic and blood-chemistry settings. Each row is one dataset. In MESA, the events are incident treated type 2 diabetes (T2D) or incident atrial fibrillation (AF), and each bin holds at least 50 participants. Other details as in Extended Data Fig. 10.

