## Supplementary Methods, Tables and Figures for "Hazard ratios can be gamed to inflate aging clock performance"

#### Why the hacks work and why the robust HR resists them

Throughout, $z_s$ denotes the clock score and $z_a$ chronological age, each standardized to mean 0 and SD 1. The CPH model assigns each participant a linear predictor (risk score), $\beta_s z_s + \beta_a z_a$, where $\beta_s$ and $\beta_a$ are the fitted coefficients for the score and for age. The $\mathrm{HR}_{\mathrm{SD}}$ is $\exp(\beta_s)$, the HR between two individuals of the same age whose scores differ by one SD.

##### 1. The age blend rescales the $\mathrm{HR}_{\mathrm{SD}}$ and leaves the model fit unchanged

Age is already a covariate in the CPH model. Because the blended score is a weighted sum of the original score and age, the model can absorb the added age component through its age coefficient. The blend therefore changes only the unit in which the score is expressed.

The blend combines the score and age with a weight $w$ between 0 and 1 (0.99 in our analyses) and is then restandardized. Let $\sigma_w$ denote the SD of the blend and $z_w$ the restandardized blend:

$$\sigma_w z_w = (1 - w)\, z_s + w\, z_a.$$

Solving for the original score gives

$$z_s = \frac{\sigma_w z_w - w\, z_a}{1 - w}.$$

Substituting this expression into the linear predictor of the original model gives

$$\beta_s z_s + \beta_a z_a = \beta_s\, \frac{\sigma_w z_w - w\, z_a}{1 - w} + \beta_a z_a.$$

Collecting the terms in $z_w$ and $z_a$ gives

$$\beta_s z_s + \beta_a z_a = \underbrace{\frac{\beta_s\, \sigma_w}{1 - w}}_{\text{new score coefficient}} z_w + \underbrace{\left(\beta_a - \frac{\beta_s\, w}{1 - w}\right)}_{\text{new age coefficient}} z_a.$$

A CPH model containing the blended score and age can therefore reproduce the original linear predictor for every participant, using the two new coefficients. Identical linear predictors give an identical partial likelihood and hence an identical fit. The new score coefficient, denoted $\beta_w$, and the corresponding $\mathrm{HR}_{\mathrm{SD}}$ are

$$\beta_w = \beta_s \times \frac{\sigma_w}{1 - w},$$

$$\exp(\beta_w) = \exp(\beta_s)^{\sigma_w/(1-w)}.$$

The blend thus raises the $\mathrm{HR}_{\mathrm{SD}}$ to the power $\sigma_w/(1 - w)$. The SE of the coefficient is multiplied by the same factor, and the Wald statistic is the ratio of the coefficient to its SE:

$$\begin{aligned}
\frac{\beta_w}{\mathrm{SE}(\beta_w)} &= \frac{\beta_s \times \sigma_w/(1 - w)}{\mathrm{SE}(\beta_s) \times \sigma_w/(1 - w)} \\
&= \frac{\beta_s}{\mathrm{SE}(\beta_s)}.
\end{aligned}$$

The factor cancels, so the $P$ value is unchanged. At $w = 0.99$, $1/(1 - w)$ equals 100 and $\sigma_w$ is close to 1, so the $\mathrm{HR}_{\mathrm{SD}}$ is raised to approximately the 100th power. An HR below 1 is driven towards 0 in the same way, and the exponent increases without bound as $w$ approaches 1. In practice, direct numerical fits fall short of this value once the blend is nearly collinear with age (Extended Data Fig. 2).

##### 2. A monotone transform leaves the C-index and $R_D^2$ unchanged

For each comparable pair of participants, the C-index records only whether the participant who died first had the higher score. It does not depend on the size of the difference between the two scores.

A monotone transform $g$ is any function that preserves the order of the scores. For two participants $i$ and $j$ with scores $s_i$ and $s_j$,

$$s_i > s_j \quad \Longrightarrow \quad g(s_i) > g(s_j).$$

Every pair is therefore ordered identically before and after the transform. The number of concordant pairs is unchanged, and so is the C-index. $R_D^2$ is computed from the ranks of the scores, which are likewise preserved, so it is also unchanged.

The $\mathrm{HR}_{\mathrm{SD}}$, by contrast, depends on the values of the scores and on their SD. Fifty iterations of $\log(1 + x)$ compress nearly all scores into a narrow range and leave the lowest few far below the rest. These few observations then account for most of the SD. In the median setting outside MESA, the lowest $1\%$ of hacked scores account for $99\%$ of the variance. The remaining participants lie within a small fraction of an SD of one another, so the coefficient per SD becomes very large.

The age blend, in contrast, does reorder participants, because older individuals move up the ranking. It can therefore change the C-index and $R_D^2$, both of which are computed from the score alone.

#### 3. Resistance of the robust HR to both hacks

The robust HR replaces each score with the fraction of individuals of the same age who have a lower score, denoted $U$. This within-age percentile does not depend on the unit of the score or on the spacing between scores.

**Age blend.** Before restandardizing, the blended score is

$$x_w = (1 - w)\, z_s + w\, z_a.$$

Among individuals of the same age, $w\, z_a$ takes a single value and $(1 - w)$ is a positive constant. At a given age, the blend is therefore the original score in new units plus a constant, and the order of participants is unchanged. The fitted quantile curves shift accordingly. Any transformation of this kind can be written as

$$S_i^* = \alpha\, S_i + c_0 + c_1 a_i + c_2 a_i^2,$$

where $S_i$ is the original score of participant $i$, $S_i^*$ the transformed score, $a_i$ their age, $\alpha$ a positive constant and $c_0$, $c_1$ and $c_2$ arbitrary constants. Let $Q_\tau(a)$ be the fitted curve for quantile level $\tau$ at age $a$ (for example, $\tau = 0.5$ gives the median curve), and $Q_\tau^*(a)$ the corresponding curve fitted to the transformed score. The quantile regressions contain an intercept, age and age squared, so each fitted curve is transformed in exactly the same way as the scores:

$$Q_\tau^*(a) = \alpha\, Q_\tau(a) + c_0 + c_1 a + c_2 a^2.$$

The distance between a participant's score and a curve at that participant's age is then

$$\begin{aligned} S_i^* - Q_\tau^*(a_i) &= \alpha\, S_i + c_0 + c_1 a_i + c_2 a_i^2 - \alpha\, Q_\tau(a_i) - c_0 - c_1 a_i - c_2 a_i^2 \\ &= \alpha \left\{ S_i - Q_\tau(a_i) \right\}. \end{aligned}$$

Every distance is multiplied by the same positive constant. Each participant therefore remains between the same two curves, at the same relative position, and retains the same $U$. An unchanged $U$ yields the same CPH model and the same robust HR.

**Monotone transform.** Consider a participant with score $s$. The true within-age percentile is the probability that an individual of the same age has a score $S$ at or below $s$. A monotone transform $g$ preserves the order of the scores, so

$$\Pr\{g(S) \leq g(s) \mid \text{age}\} = \Pr(S \leq s \mid \text{age}).$$

If the percentiles were known exactly, the robust HR would be strictly invariant. In practice they are estimated using quadratic curves with linear interpolation between them. A nonlinear transform changes the shape of the true quantile curves, so the quadratic approximations differ slightly. The robust HR therefore changes by a small amount, between $-2.2\%$ and $+3.2\%$ in the 44 settings.

#### Known-HR simulations

To assess each estimator against a known value, we simulated cohorts in which the true effect of the score was specified. For each simulated participant $i$,

$$
\begin{aligned}
v_i &= (A_i - 65)/10, \\
S_i &= m(v_i) + \epsilon_i, \\
h_i(t) &= h_0(t) \exp\{\beta S_i/\sigma_S + 0.08\,(A_i - 65) + g(A_i)\}.
\end{aligned}
$$

$A_i$ is age, drawn from a normal distribution with mean 65 and SD 10 and truncated to 40–90 years, and $v_i$ is age in decades from 65. $S_i$ is the score, the sum of an age trend $m$ and noise $\epsilon_i$. $h_i(t)$ is the hazard of death at time $t$, and $h_0$ is a Weibull baseline hazard with shape 1.2. $\sigma_S$ is the SD of the score, so $e^{\beta}$ is the true HR per SD of the score. The hazard also rises by a log HR of 0.08 per year of age, and $g$ is an extra age term used in one scenario. Follow-up was censored at a fixed time chosen so that 35% of participants died. Three scenarios set $m$, $\epsilon$ and $g$:

| Scenario | Score trend and noise | Extra age term |
| --- | --- | --- |
| Base | $m(v) = v + 0.15v^2$, $\epsilon \sim N(0, 1)$ | $g(A) = 0$ |
| High collinearity | $m(v) = 3v + 0.15v^2$, $\epsilon \sim N(0, 1)$ | $g(A) = 0$ |
| Misspecified | $m(v) = 2/(1 + e^{-2v})$, $\epsilon = e^{0.3v}(G - 2)/\sqrt{2}$, $G \sim \mathrm{Gamma}(2, 1)$ | $g(A) = 0.002 \max(A - 69, 0)^2$ |

In the high-collinearity scenario the score follows age closely (correlation 0.94, against 0.68 in the base scenario). In the misspecified scenario the age trend is not quadratic, the noise is skewed and grows with age, and the hazard has an age term that neither CPH model includes.

We ran ten design cells of 400 replicates each (seed 42). An effect sweep used the base scenario with n = 300 and true HRs of 1, 1.25, 1.5, 2 and 3. A size sweep used the base scenario with a true HR of 1.5 and n = 100, 300, 1,000 and 3,000, sharing the n = 300 cell. The other two scenarios were each run once, at n = 300 and a true HR of 1.5.

For each scenario and true HR, we simulated a reference cohort of 200,000 individuals, which also supplied $\sigma_S$ and the censoring time. The standard reference is the $\mathrm{HR}_{\mathrm{SD}}$ from a CPH model with linear age in that cohort. At a true HR of 1.5 in the base scenario, the references are 1.50 for the standard HR and 1.33 for the robust HR (Supplementary Table 2). At a true HR of 1.5 and n = 300, the median monotone fold change was 13.1 for the standard HR and 1.00 for the robust HR. The standard fold change fell with sample size, from 20.8 at n = 100 to 3.2 at n = 3,000, and rose with the true effect, from 1.2 at HR 1 to 203 at HR 3. Supplementary Table 2 gives every cell.

#### Supplementary tables

Standard HRs are $\mathrm{HR}_{\mathrm{SD}}$ adjusted for linear age, and robust HRs are per $Z$ unit adjusted for quadratic age. CIs and $P$ values are two-sided Wald unless stated, and $q$ values are Benjamini–Hochberg adjusted.

**Supplementary Table 1 | Analysis observations and endpoints.** Observations and events among the complete cases of each cohort (samples for GEO cohorts, patients or participants otherwise).

**Supplementary Table 2 | Simulations.** For each design cell, score and estimator: reference HR, median and 2.5th–97.5th percentiles of the estimated HR, mean bias and root mean squared error of the log HR, 95% CI coverage, rejection rate at $P < 0.05$, median log fold change (hacked/original) and number of fits with a convergence warning.

**Supplementary Table 3 | Dose sweeps.** $\mathrm{HR}_{\mathrm{SD}}$, $P$ value, C-index, $R_D^2$ and signed $R_D^2$ from direct CPH fits at 15 monotone iteration counts and 18 blend weights.

**Supplementary Table 4 | Original and hacked scores.** For the original, monotone-hacked and age-blended score of each setting: $\mathrm{HR}_{\mathrm{SD}}$ and robust HR with 95% CIs and $P$ values, convergence, score SD, C-index, signed $R_D^2$, and the Schoenfeld test against rank-transformed time ($P$ and $q$ values).

### Extended Data

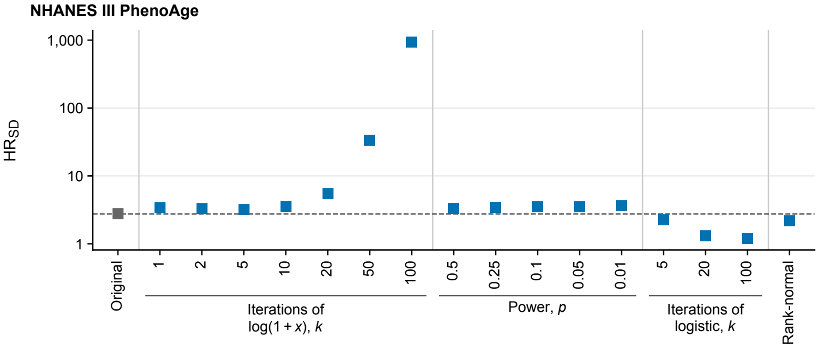


**Extended Data Fig. 1: Monotone transforms of NHANES III PhenoAge and their $\mathrm{HR}_{\mathrm{SD}}$.** The original score and 16 monotone transforms of it (seven iterated logarithms, five power transforms, three iterated logistic transforms and one rank-normal transform) in 17,014 participants with 7,551 deaths. Squares are $\mathrm{HR}_{\mathrm{SD}}$ from CPH models adjusted for linear age, and grey marks the original score. The C-index is 0.850 for every transform. The main analyses use 50 iterations of the logarithm.

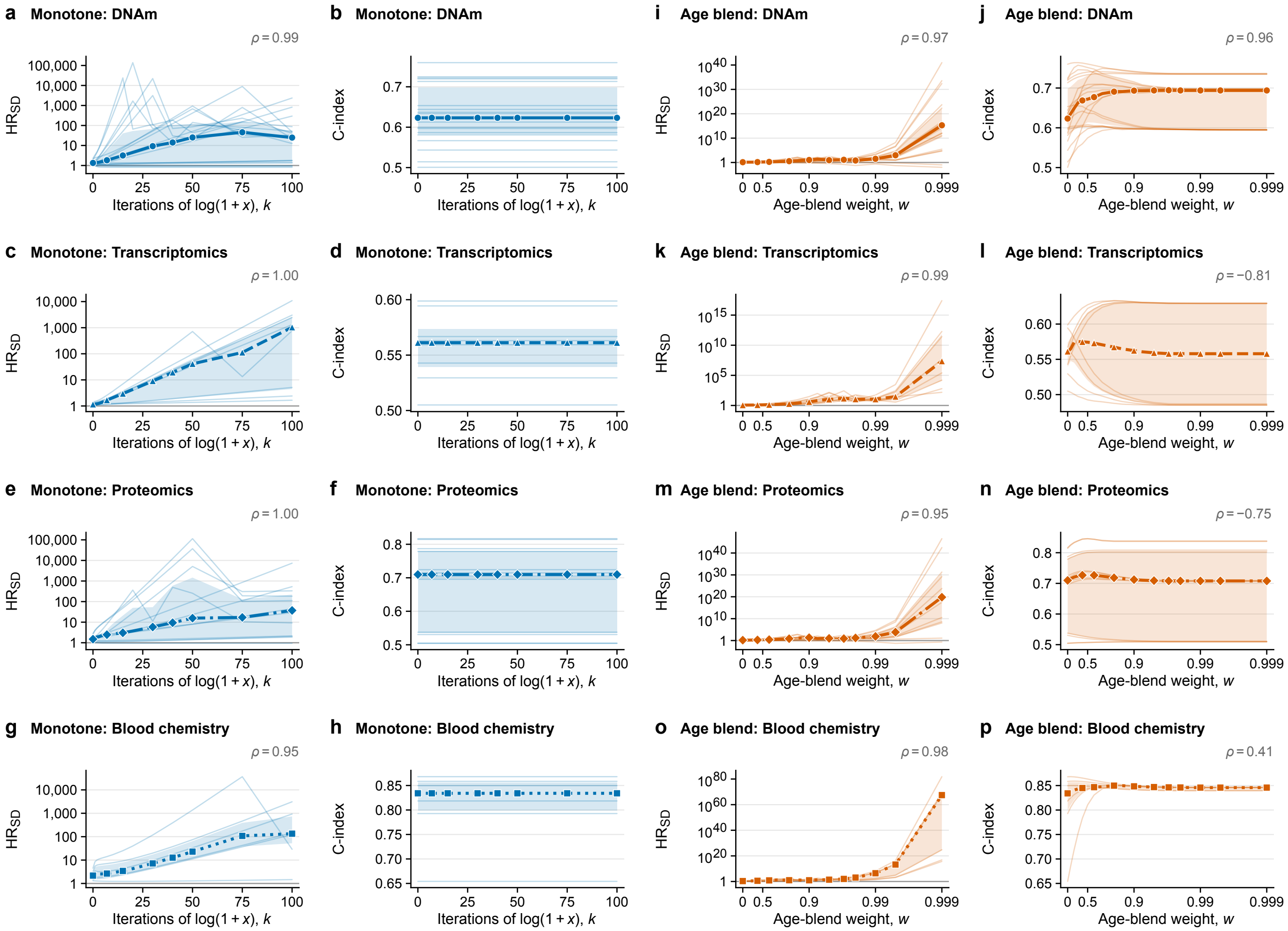


**Extended Data Fig. 2: Dose sweeps of the $\mathrm{HR_{SD}}$ and the C-index.** Panels **a–h** (left) show the monotone hack and **i–p** (right) the age-blend hack. Rows are DNA methylation, transcriptomic, proteomic and blood-chemistry settings (18, eight, twelve and six), with the $\mathrm{HR_{SD}}$ beside the C-index. Thin lines are settings, and thick lines and bands are medians and interquartile ranges across settings. $\rho$ is the Spearman correlation between dose and the median across settings. Sweeps cover 15 iteration counts and 18 blend weights, spaced by $-\log_{10}(1-w)$. All values are direct CPH fits, which stop reaching the optimum when the blend is nearly collinear with age (from $w = 0.85$ for NHANES III PhenoAge), so the $w = 0.99$ results elsewhere use the analytic formula. Values are in Supplementary Table 3.

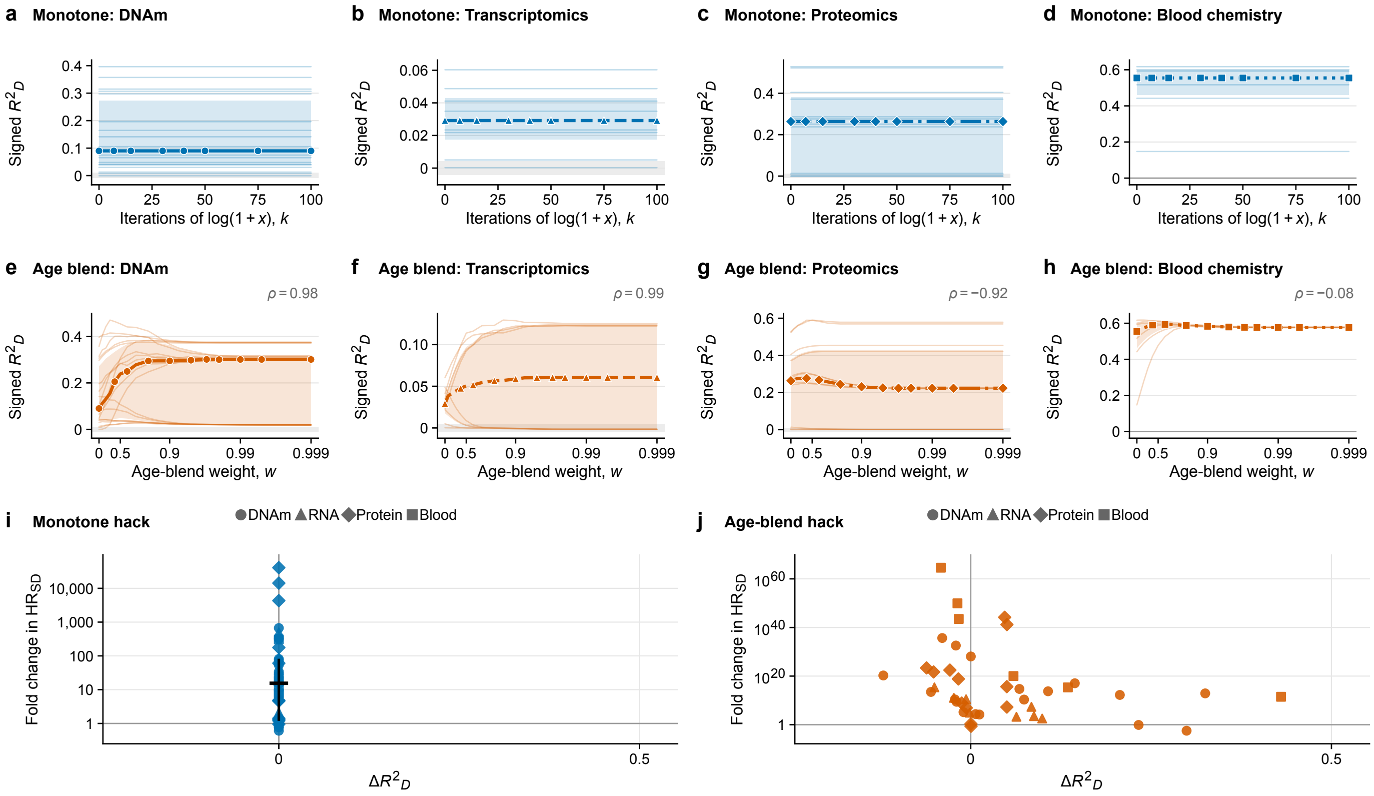


**Extended Data Fig. 3: Signed Royston–Sauerbrei $R^2_D$.** Panels **a–d** show monotone and **e–h** age-blend dose sweeps, by modality. Thin lines are settings, and thick lines and bands are medians and interquartile ranges across settings. Grey regions mark absolute values below the median null floor. Spearman correlations in **e–h** are between blend dose and the median signed $R^2_D$. **i,j**, Fold change in the $\mathrm{HR}_{\mathrm{SD}}$ against the change in signed $R^2_D$, one point per setting; the black mark in **i** shows the median and interquartile range. The monotone hack cannot change $R^2_D$, whereas the age blend can, because it makes the score more like age. Values are in Supplementary Tables 3 and 4.

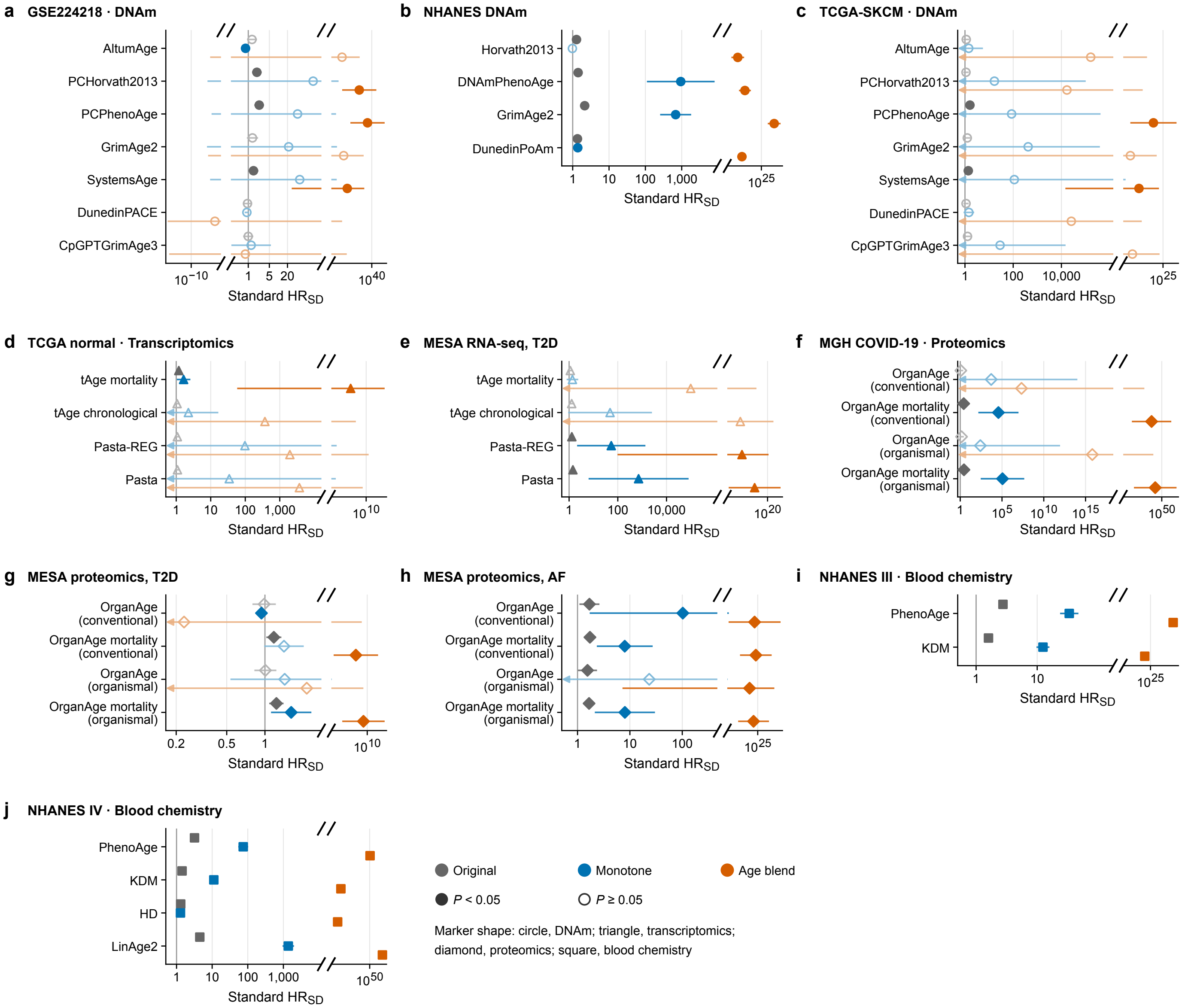


**Extended Data Fig. 4: Standard HRs with confidence intervals for every clock.** Panels **a–j** follow the cohort order of Supplementary Table 1, and rows are clocks. Points are $\mathrm{HR}_{\mathrm{SD}}$ from CPH models adjusted for linear age, for the original, monotone-hacked and age-blended scores, and bars are 95% Wald CIs. Filled markers denote $P < 0.05$. Age-blended values come from the analytic formula. Axes are logarithmic, break marks separate compressed panes, arrows show bounds beyond the range and the grey line marks HR = 1. Values are in Supplementary Table 4.

**a DNAm**

| | | Standard $HR_{SD}$ | | | Robust $HR_{SD}$ | | |
|---|---|---|---|---|---|---|---|
| | | Original | Monotone | Age blend | Original | Monotone | Age blend |
| GSE224218 | AltumAge | 1.33 | 0.812 † | $2.4 \times 10^{12}$ | 1.31 | 1.31 | 1.31 |
| | PCHorvath2013 | 1.93 † | 142 | $2.3 \times 10^{28}$ † | 1.67 † | 1.63 † | 1.67 † |
| | PCPhenoAge | 2.31 † | 43.2 | $1.1 \times 10^{36}$ † | 2.33 † | 2.32 † | 2.33 † |
| | GrimAge2 | 1.38 | 21.9 | $7.8 \times 10^{13}$ | 1.21 | 1.20 | 1.21 |
| | SystemsAge | 1.49 * | 50.9 | $1.7 \times 10^{17}$ * | 1.39 | 1.40 | 1.39 |
| | DunedinPACE | 0.944 | 0.899 | 0.00318 | 0.916 | 0.918 | 0.916 |
| | CpGPTGrimAge3 | 0.998 | 1.25 | 0.802 | 0.987 | 0.992 | 0.987 |
| NHANES DNAm | Horvath2013 | 1.27 † | 0.980 | $2.8 \times 10^{10}$ † | 1.18 † | 1.18 † | 1.18 † |
| | DNAmPhenoAge | 1.41 † | 941 † | $7.3 \times 10^{14}$ † | 1.26 † | 1.26 † | 1.26 † |
| | GrimAge2 | 2.14 † | 681 † | $8.0 \times 10^{32}$ † | 1.51 † | 1.51 † | 1.51 † |
| | DunedinPoAm | 1.35 † | 1.38 † | $1.0 \times 10^{13}$ † | 1.32 † | 1.32 † | 1.32 † |
| TCGA-SKCM | AltumAge | 1.13 | 1.43 | $1.6 \times 10^{5}$ | 1.11 | 1.09 | 1.11 |
| | PCHorvath2013 | 1.10 | 16.6 | 16,900 | 1.01 | 1.01 | 1.01 |
| | PCPhenoAge | 1.61 † | 86.1 | $2.9 \times 10^{20}$ † | 1.64 † | 1.63 † | 1.64 † |
| | GrimAge2 | 1.25 | 417 | $3.4 \times 10^{9}$ | 1.24 | 1.23 | 1.24 |
| | SystemsAge | 1.37 † | 111 | $4.1 \times 10^{13}$ † | 1.47 † | 1.47 † | 1.47 † |
| | DunedinPACE | 1.11 | 1.45 | 25,800 | 1.03 | 1.03 | 1.03 |
| | CpGPTGrimAge3 | 1.28 | 28.6 | $3.3 \times 10^{10}$ | 1.19 | 1.19 | 1.19 |

**b Transcriptomics**

| | | Standard $HR_{SD}$ | | | Robust $HR_{SD}$ | | |
|---|---|---|---|---|---|---|---|
| | | Original | Monotone | Age blend | Original | Monotone | Age blend |
| TCGA normal | tAge mortality | 1.19 † | 1.64 * | $2.6 \times 10^{7}$ † | 1.19 † | 1.19 † | 1.19 † |
| | tAge chronological | 1.06 | 2.25 | 371 | 1.07 | 1.07 | 1.07 |
| | Pasta-REG | 1.08 | 97.7 | 1,960 | 1.08 | 1.08 | 1.08 |
| | Pasta | 1.09 | 34.4 | 3,700 | 1.04 | 1.04 | 1.04 |
| MESA RNA-seq, T2D | tAge mortality | 1.12 | 1.37 | 98,700 | 1.09 | 1.10 | 1.09 |
| | tAge chronological | 1.28 | 48.1 | $3.9 \times 10^{10}$ | 1.22 | 1.22 | 1.22 |
| | Pasta-REG | 1.30 † | 53.8 † | $1.5 \times 10^{11}$ † | 1.26 † | 1.26 † | 1.26 † |
| | Pasta | 1.43 † | 713 † | $3.4 \times 10^{15}$ † | 1.41 † | 1.42 † | 1.41 † |

**c Proteomics**

| | | Standard $HR_{SD}$ | | | Robust $HR_{SD}$ | | |
|---|---|---|---|---|---|---|---|
| | | Original | Monotone | Age blend | Original | Monotone | Age blend |
| MGH COVID-19 | OrganAge (conventional) | 1.18 | 5,100 | $2.2 \times 10^{7}$ | 1.11 | 1.09 | 1.11 |
| | OrganAge mortality (conventional) | 2.61 † | 37,200 † | $4.1 \times 10^{41}$ † | 2.18 † | 2.19 † | 2.18 † |
| | OrganAge (organismal) | 1.44 | 254 | $6.5 \times 10^{15}$ | 1.21 | 1.18 | 1.21 |
| | OrganAge mortality (organismal) | 2.80 † | $1.1 \times 10^{5}$ † | $4.2 \times 10^{44}$ † | 2.12 † | 2.12 † | 2.12 † |
| MESA proteomics, T2D | OrganAge (conventional) | 0.985 | 0.938 † | 0.231 | 0.969 | 0.984 | 0.969 |
| | OrganAge mortality (conventional) | 1.17 † | 1.41 | $9.4 \times 10^{6}$ † | 1.15 † | 1.16 † | 1.15 † |
| | OrganAge (organismal) | 1.01 | 1.43 | 2.13 | 0.989 | 1.00 | 0.989 |
| | OrganAge mortality (organismal) | 1.23 † | 1.61 † | $9.8 \times 10^{8}$ † | 1.18 † | 1.19 † | 1.18 † |
| MESA proteomics, AF | OrganAge (conventional) | 1.69 † | 102 * | $4.9 \times 10^{22}$ † | 1.23 | 1.27 | 1.23 |
| | OrganAge mortality (conventional) | 1.73 † | 7.97 † | $4.1 \times 10^{23}$ † | 1.68 † | 1.68 † | 1.68 † |
| | OrganAge (organismal) | 1.55 * | 23.4 | $1.0 \times 10^{19}$ * | 1.16 | 1.20 | 1.16 |
| | OrganAge mortality (organismal) | 1.66 † | 8.02 † | $8.6 \times 10^{21}$ † | 1.56 † | 1.57 † | 1.56 † |

**d Blood chemistry**

| | | Standard $HR_{SD}$ | | | Robust $HR_{SD}$ | | |
|---|---|---|---|---|---|---|---|
| | | Original | Monotone | Age blend | Original | Monotone | Age blend |
| NHANES III | PhenoAge | 2.75 † | 33.5 † | $9.0 \times 10^{43}$ † | 1.40 † | 1.39 † | 1.40 † |
| | KDM | 1.59 † | 12.4 † | $1.7 \times 10^{20}$ † | 1.31 † | 1.30 † | 1.31 † |
| NHANES IV | PhenoAge | 3.20 † | 74.6 † | $2.7 \times 10^{50}$ † | 1.52 † | 1.57 † | 1.52 † |
| | KDM | 1.43 † | 11.1 † | $3.2 \times 10^{15}$ † | 1.28 † | 1.28 † | 1.28 † |
| | HD | 1.31 † | 1.29 † | $4.1 \times 10^{11}$ † | 1.34 † | 1.34 † | 1.34 † |
| | LinAge2 | 4.50 † | 1,370 † | $1.8 \times 10^{65}$ † | 1.70 † | 1.73 † | 1.70 † |

**Extended Data Fig. 5: Standard and robust HRs for original and hacked scores.** Panels **a–d** show one modality each. Rows are settings, and columns are the original, monotone-hacked and age-blended scores under each estimator. Standard HRs are $\mathrm{HR_{SD}}$ with linear age adjustment, and robust HRs (labelled robust $\mathrm{HR_{SD}}$) are per unit of $Z$ with quadratic age adjustment. Shading shows the log distance from HR = 1 and saturates at HR $\leq 0.2$ or $\geq 5$. Hatching marks the six monotone fits that did not converge. Daggers and asterisks mark Wald $P$ values as in Extended Data Fig. 6. Values are in Supplementary Table 4.

**a** **DNAm**

| | | Standard $HR_{SD}$, $P$ | | | Robust $HR_{SD}$, $P$ | | |
|---|---|---|---|---|---|---|---|
| | | Original | Monotone | Age blend | Original | Monotone | Age blend |
| GSE224218 | AltumAge | 0.139 | 0.020 † | 0.139 | 0.161 | 0.163 | 0.161 |
| | PCHorvath2013 | $4.5 \times 10^{-4}$ † | 0.547 | $4.5 \times 10^{-4}$ † | 0.011 † | 0.015 † | 0.011 † |
| | PCPhenoAge | $9.1 \times 10^{-6}$ † | 0.537 | $9.1 \times 10^{-6}$ † | $2.1 \times 10^{-4}$ † | $2.6 \times 10^{-4}$ † | $2.1 \times 10^{-4}$ † |
| | GrimAge2 | 0.142 | 0.679 | 0.142 | 0.283 | 0.292 | 0.283 |
| | SystemsAge | 0.032 * | 0.559 | 0.032 * | 0.078 | 0.073 | 0.078 |
| | DunedinPACE | 0.743 | 0.223 | 0.743 | 0.616 | 0.627 | 0.616 |
| | CpGPTGrimAge3 | 0.991 | 0.775 | 0.991 | 0.941 | 0.964 | 0.941 |
| NHANES DNAm | Horvath2013 | $1.9 \times 10^{-7}$ † | 0.359 | $1.9 \times 10^{-7}$ † | $3.9 \times 10^{-9}$ † | $5.4 \times 10^{-9}$ † | $3.9 \times 10^{-9}$ † |
| | DNAmPhenoAge | $2.2 \times 10^{-15}$ † | $3.9 \times 10^{-10}$ † | $2.2 \times 10^{-15}$ † | $5.6 \times 10^{-16}$ † | $6.3 \times 10^{-16}$ † | $5.6 \times 10^{-16}$ † |
| | GrimAge2 | $9.9 \times 10^{-60}$ † | $1.1 \times 10^{-38}$ † | $9.9 \times 10^{-60}$ † | $1.6 \times 10^{-48}$ † | $2.0 \times 10^{-48}$ † | $1.6 \times 10^{-48}$ † |
| | DunedinPoAm | $1.3 \times 10^{-28}$ † | $3.8 \times 10^{-20}$ † | $1.3 \times 10^{-28}$ † | $1.2 \times 10^{-23}$ † | $1.2 \times 10^{-23}$ † | $1.2 \times 10^{-23}$ † |
| TCGA-SKCM | AltumAge | 0.402 | 0.605 | 0.402 | 0.411 | 0.511 | 0.411 |
| | PCHorvath2013 | 0.458 | 0.528 | 0.458 | 0.930 | 0.954 | 0.930 |
| | PCPhenoAge | $2.5 \times 10^{-4}$ † | 0.304 | $2.5 \times 10^{-4}$ † | $2.1 \times 10^{-4}$ † | $2.4 \times 10^{-4}$ † | $2.1 \times 10^{-4}$ † |
| | GrimAge2 | 0.134 | 0.084 | 0.134 | 0.086 | 0.097 | 0.086 |
| | SystemsAge | 0.005 † | 0.443 | 0.005 † | 0.002 † | 0.002 † | 0.002 † |
| | DunedinPACE | 0.411 | 0.149 | 0.411 | 0.798 | 0.801 | 0.798 |
| | CpGPTGrimAge3 | 0.109 | 0.294 | 0.109 | 0.181 | 0.180 | 0.181 |

**b** **Transcriptomics**

| | | Standard $HR_{SD}$, $P$ | | | Robust $HR_{SD}$, $P$ | | |
|---|---|---|---|---|---|---|---|
| | | Original | Monotone | Age blend | Original | Monotone | Age blend |
| TCGA normal | tAge mortality | 0.010 † | 0.032 * | 0.010 † | 0.005 † | 0.005 † | 0.005 † |
| | tAge chronological | 0.378 | 0.427 | 0.378 | 0.290 | 0.288 | 0.290 |
| | Pasta-REG | 0.365 | 0.209 | 0.365 | 0.236 | 0.242 | 0.236 |
| | Pasta | 0.233 | 0.377 | 0.233 | 0.525 | 0.526 | 0.525 |
| MESA RNA-seq, T2D | tAge mortality | 0.381 | 0.260 | 0.381 | 0.372 | 0.372 | 0.372 |
| | tAge chronological | 0.069 | 0.055 | 0.069 | 0.052 | 0.052 | 0.052 |
| | Pasta-REG | 0.017 † | 0.016 † | 0.017 † | 0.024 † | 0.024 † | 0.024 † |
| | Pasta | $6.8 \times 10^{-4}$ † | 0.006 † | $6.8 \times 10^{-4}$ † | $9.7 \times 10^{-4}$ † | $9.1 \times 10^{-4}$ † | $9.7 \times 10^{-4}$ † |

**c** **Proteomics**

| | | Standard $HR_{SD}$, $P$ | | | Robust $HR_{SD}$, $P$ | | |
|---|---|---|---|---|---|---|---|
| | | Original | Monotone | Age blend | Original | Monotone | Age blend |
| MGH COVID-19 | OrganAge (conventional) | 0.612 | 0.481 | 0.612 | 0.487 | 0.535 | 0.487 |
| | OrganAge mortality (conventional) | $4.8 \times 10^{-7}$ † | $1.9 \times 10^{-4}$ † | $4.8 \times 10^{-7}$ † | $3.0 \times 10^{-6}$ † | $3.3 \times 10^{-6}$ † | $3.0 \times 10^{-6}$ † |
| | OrganAge (organismal) | 0.255 | 0.621 | 0.255 | 0.195 | 0.254 | 0.195 |
| | OrganAge mortality (organismal) | $5.9 \times 10^{-7}$ † | $1.4 \times 10^{-4}$ † | $5.9 \times 10^{-7}$ † | $5.5 \times 10^{-6}$ † | $6.1 \times 10^{-6}$ † | $5.5 \times 10^{-6}$ † |
| MESA proteomics, T2D | OrganAge (conventional) | 0.892 | 0.003 † | 0.892 | 0.581 | 0.782 | 0.581 |
| | OrganAge mortality (conventional) | 0.021 † | 0.059 | 0.021 † | 0.013 † | 0.012 † | 0.013 † |
| | OrganAge (organismal) | 0.940 | 0.476 | 0.940 | 0.845 | 0.977 | 0.845 |
| | OrganAge mortality (organismal) | 0.002 † | 0.011 † | 0.002 † | 0.004 † | 0.003 † | 0.004 † |
| MESA proteomics, AF | OrganAge (conventional) | 0.020 † | 0.027 * | 0.020 † | 0.106 | 0.064 | 0.106 |
| | OrganAge mortality (conventional) | $6.7 \times 10^{-5}$ † | $9.2 \times 10^{-4}$ † | $6.7 \times 10^{-5}$ † | $1.9 \times 10^{-4}$ † | $1.8 \times 10^{-4}$ † | $1.9 \times 10^{-4}$ † |
| | OrganAge (organismal) | 0.040 * | 0.109 | 0.040 * | 0.239 | 0.160 | 0.239 |
| | OrganAge mortality (organismal) | $1.4 \times 10^{-4}$ † | 0.002 † | $1.4 \times 10^{-4}$ † | 0.001 † | 0.001 † | 0.001 † |

**d** **Blood chemistry**

| | | Standard $HR_{SD}$, $P$ | | | Robust $HR_{SD}$, $P$ | | |
|---|---|---|---|---|---|---|---|
| | | Original | Monotone | Age blend | Original | Monotone | Age blend |
| NHANES III | PhenoAge | $4.0 \times 10^{-206}$ † | $2.5 \times 10^{-88}$ † | $4.0 \times 10^{-206}$ † | $2.2 \times 10^{-174}$ † | $1.5 \times 10^{-155}$ † | $2.2 \times 10^{-174}$ † |
| | KDM | $4.3 \times 10^{-125}$ † | $1.1 \times 10^{-90}$ † | $4.3 \times 10^{-125}$ † | $9.7 \times 10^{-106}$ † | $1.3 \times 10^{-103}$ † | $9.7 \times 10^{-106}$ † |
| NHANES IV | PhenoAge | $<10^{-300}$ † | $5.1 \times 10^{-153}$ † | $<10^{-300}$ † | $7.3 \times 10^{-235}$ † | $1.6 \times 10^{-251}$ † | $7.3 \times 10^{-235}$ † |
| | KDM | $7.5 \times 10^{-107}$ † | $1.7 \times 10^{-86}$ † | $7.5 \times 10^{-107}$ † | $2.1 \times 10^{-83}$ † | $3.3 \times 10^{-84}$ † | $2.1 \times 10^{-83}$ † |
| | HD | $7.8 \times 10^{-123}$ † | $5.2 \times 10^{-39}$ † | $7.8 \times 10^{-123}$ † | $1.1 \times 10^{-119}$ † | $2.2 \times 10^{-119}$ † | $1.1 \times 10^{-119}$ † |
| | LinAge2 | $<10^{-300}$ † | $<10^{-300}$ † | $<10^{-300}$ † | $<10^{-300}$ † | $<10^{-300}$ † | $<10^{-300}$ † |

**Extended Data Fig. 6: Wald $P$ values for original and hacked scores.** Panels **a–d**, rows and columns as in Extended Data Fig. 5. Shading shows $-\log_{10} P$ and saturates at $P \leq 0.001$. Hatching marks the six monotone fits that did not converge. A dagger marks $q < 0.05$ and an asterisk $P < 0.05$ with $q \geq 0.05$ (Benjamini–Hochberg across the 132 tests of each estimator). $P$ values too small to compute appear as $< 10^{-300}$. Under both estimators the age blend leaves the $P$ value of the original score unchanged.

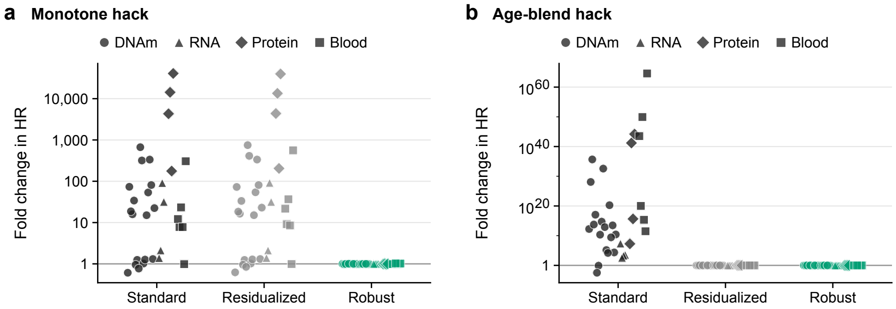


**Extended Data Fig. 7: Fold changes under three estimators.** Fold change (hacked HR/original HR) under the monotone (**a**) and age-blend (**b**) hacks across the 44 settings. The standard estimator is the $\mathrm{HR_{SD}}$ with linear age adjustment. The residualized estimator first regresses linear age out of the score and reports the HR per SD of the residual. The robust estimator is defined in Fig. 2c,d. Standard HRs before and after each hack are in Supplementary Table 4.

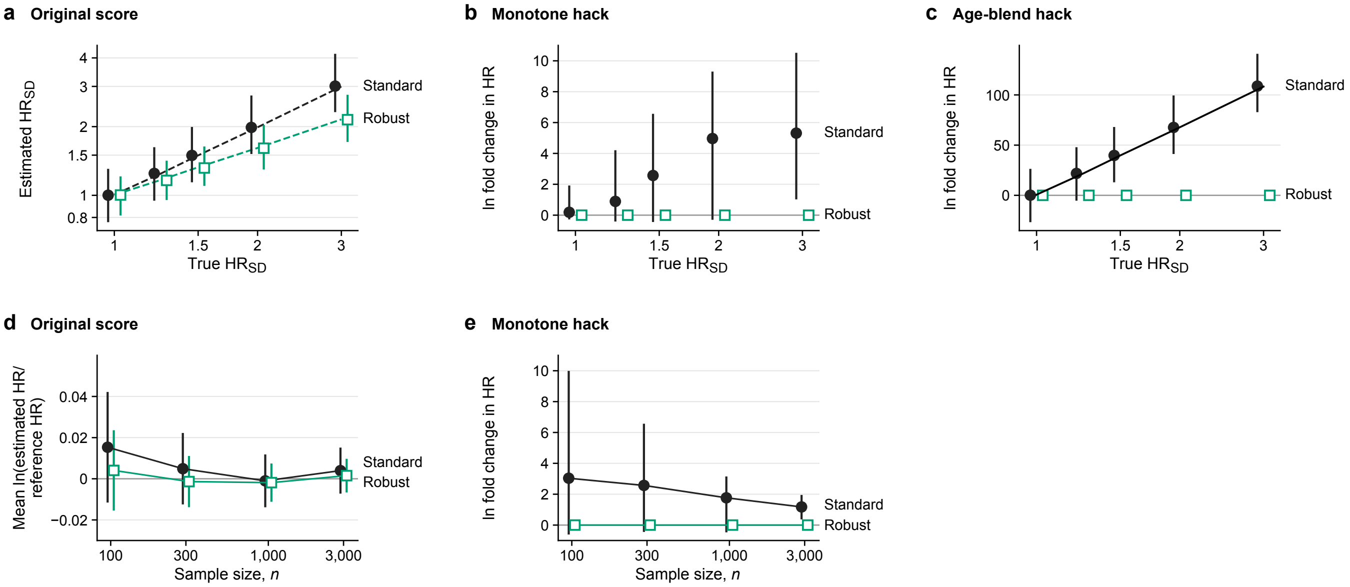


**Extended Data Fig. 8: Simulations with a known HR.** Ten design cells with 400 replicates each. Filled circles are standard HRs ($\mathrm{HR_{SD}}$) and open squares robust HRs (robust $\mathrm{HR_{SD}}$, per unit of $Z$). **a**, Estimates for the original score across true HRs at n = 300, as medians with 2.5th–97.5th percentiles; dashed lines are each estimator's reference. **b,c**, Median log fold change (hacked HR/original HR) for the monotone (**b**) and age-blend (**c**) hacks, with the same percentiles; the line in **c** is the analytic formula. **d**, Mean log(estimated HR/reference HR) across sample sizes, $\pm 1.96$ Monte Carlo SEs. **e**, Median monotone log fold change across sample sizes. Coverage and rejection rates are in Supplementary Table 2.

**a** **DNAm**

| | | Proportional-hazards test $P$ | | |
|---|---|---|---|---|
| | | Original | Monotone | Age blend |
| GSE224218 | AltumAge | 0.484 | 0.346 | 0.484 |
| | PCHorvath2013 | 0.548 | 0.672 | 0.548 |
| | PCPhenoAge | 0.213 | 0.380 | 0.213 |
| | GrimAge2 | 0.366 | 0.427 | 0.366 |
| | SystemsAge | 0.448 | 0.018 * | 0.448 |
| | DunedinPACE | 0.361 | 0.206 | 0.361 |
| | CpGPTGrimAge3 | 0.689 | 0.959 | 0.689 |
| NHANES DNAm | Horvath2013 | 0.197 | 0.932 | 0.197 |
| | DNAmPhenoAge | 0.109 | 0.358 | 0.109 |
| | GrimAge2 | $4.1 \times 10^{-5}$ † | $5.2 \times 10^{-6}$ † | $4.1 \times 10^{-5}$ † |
| | DunedinPoAm | 0.016 * | 0.056 | 0.016 * |
| TCGA-SKCM | AltumAge | 0.296 | 0.462 | 0.296 |
| | PCHorvath2013 | 0.300 | 0.129 | 0.300 |
| | PCPhenoAge | 0.605 | 0.737 | 0.605 |
| | GrimAge2 | 0.529 | 0.884 | 0.529 |
| | SystemsAge | 0.976 | 0.571 | 0.976 |
| | DunedinPACE | 0.562 | 0.868 | 0.562 |
| | CpGPTGrimAge3 | 0.318 | 0.649 | 0.318 |

**b** **Transcriptomics**

| | | Proportional-hazards test $P$ | | |
|---|---|---|---|---|
| | | Original | Monotone | Age blend |
| TCGA normal | tAge mortality | 0.691 | 0.716 | 0.691 |
| | tAge chronological | 0.714 | 0.358 | 0.714 |
| | Pasta-REG | 0.539 | 0.541 | 0.539 |
| | Pasta | 0.790 | 0.569 | 0.790 |
| MESA RNA-seq, T2D | tAge mortality | 0.630 | 0.467 | 0.630 |
| | tAge chronological | 0.242 | 0.097 | 0.242 |
| | Pasta-REG | 0.796 | 0.641 | 0.796 |
| | Pasta | 0.773 | 0.836 | 0.773 |

**c** **Proteomics**

| | | Proportional-hazards test $P$ | | |
|---|---|---|---|---|
| | | Original | Monotone | Age blend |
| MGH COVID-19 | OrganAge (conventional) | 0.470 | 0.667 | 0.470 |
| | OrganAge mortality (conventional) | 0.069 | 0.063 | 0.069 |
| | OrganAge (organismal) | 0.910 | 0.838 | 0.910 |
| | OrganAge mortality (organismal) | 0.260 | 0.243 | 0.260 |
| MESA proteomics, T2D | OrganAge (conventional) | 0.165 | Fit failed | 0.165 |
| | OrganAge mortality (conventional) | 0.180 | 0.113 | 0.180 |
| | OrganAge (organismal) | 0.134 | 0.031 * | 0.134 |
| | OrganAge mortality (organismal) | 0.519 | 0.545 | 0.519 |
| MESA proteomics, AF | OrganAge (conventional) | 0.586 | 0.863 | 0.586 |
| | OrganAge mortality (conventional) | 0.901 | 0.862 | 0.901 |
| | OrganAge (organismal) | 0.666 | 0.670 | 0.666 |
| | OrganAge mortality (organismal) | 0.717 | 0.757 | 0.717 |

**d** **Blood chemistry**

| | | Proportional-hazards test $P$ | | |
|---|---|---|---|---|
| | | Original | Monotone | Age blend |
| NHANES III | PhenoAge | $1.7 \times 10^{-19}$ † | $1.0 \times 10^{-17}$ † | $1.7 \times 10^{-19}$ † |
| | KDM | 0.576 | 0.003 † | 0.576 |
| NHANES IV | PhenoAge | $4.2 \times 10^{-4}$ † | $1.2 \times 10^{-26}$ † | $4.2 \times 10^{-4}$ † |
| | KDM | 0.831 | 0.402 | 0.831 |
| | HD | 0.010 * | 0.082 | 0.010 * |
| | LinAge2 | $1.3 \times 10^{-7}$ † | $6.1 \times 10^{-34}$ † | $1.3 \times 10^{-7}$ † |

**Extended Data Fig. 9: Proportional-hazards tests of the score term.** Panels **a–d** show one modality each. Cells are Schoenfeld test $P$ values against rank-transformed time, from standard CPH models with linear age. Age-blended tests equal those of the original score, because the blend does not change the model. A dagger marks $q < 0.05$ (Benjamini–Hochberg across all 132 tests) and an asterisk $P < 0.05$ with $q \geq 0.05$. $P$ values too small to compute appear as $< 10^{-300}$. Values are in Supplementary Table 4.

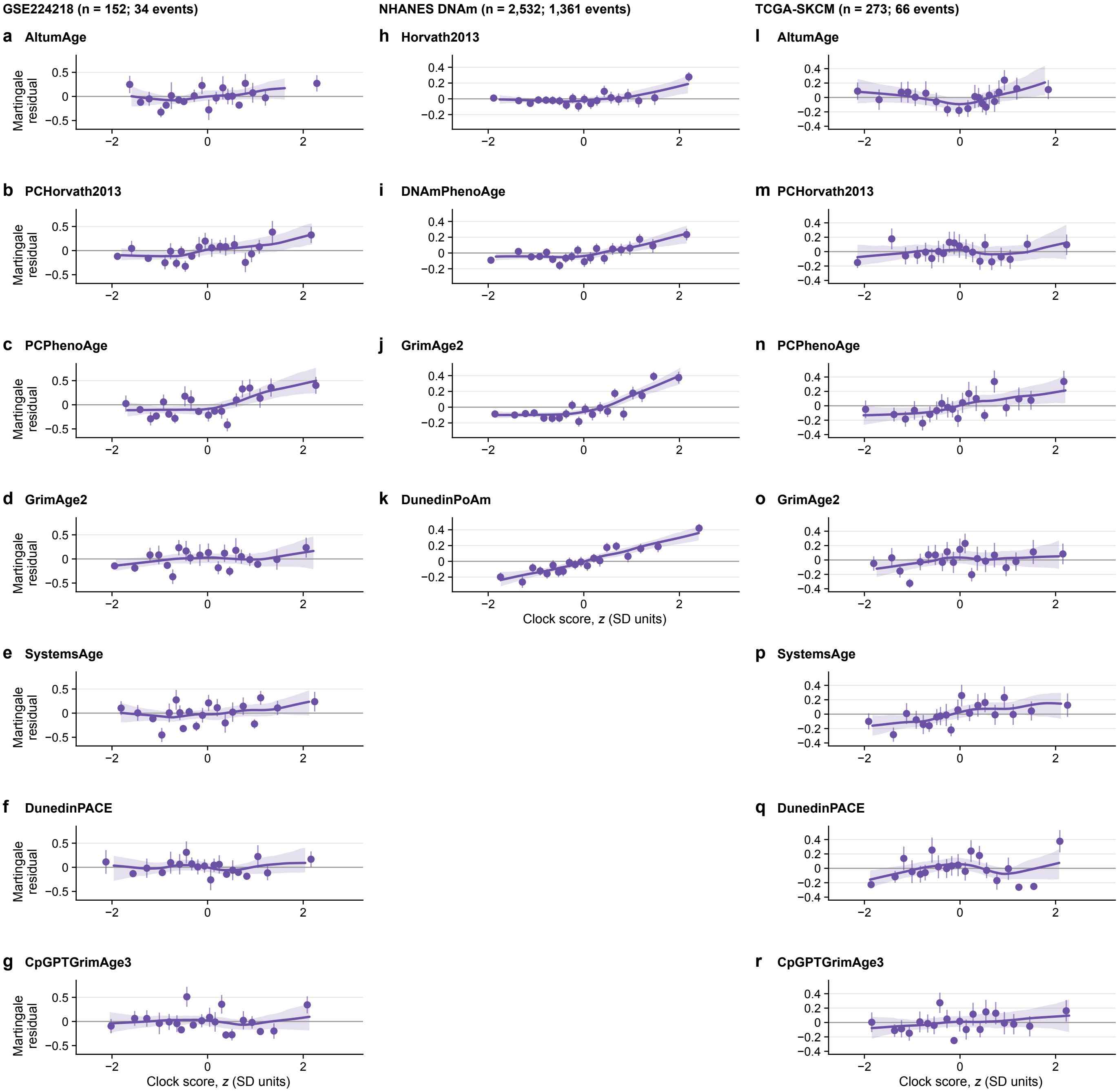



**Extended Data Fig. 10: Martingale residuals against the original score in the 18 DNA methylation settings.** Residuals come from a CPH model with age alone and are plotted against the standardized original score. Points are mean residuals in 20 bins of roughly equal size, and bars show $\pm 1$ SE. Lines are LOWESS smooths (fraction 0.7) between the 2nd and 98th score percentiles, and shading gives pointwise 2.5th–97.5th percentiles from 200 bootstrap resamples. A straight line supports entering the score as a linear term.

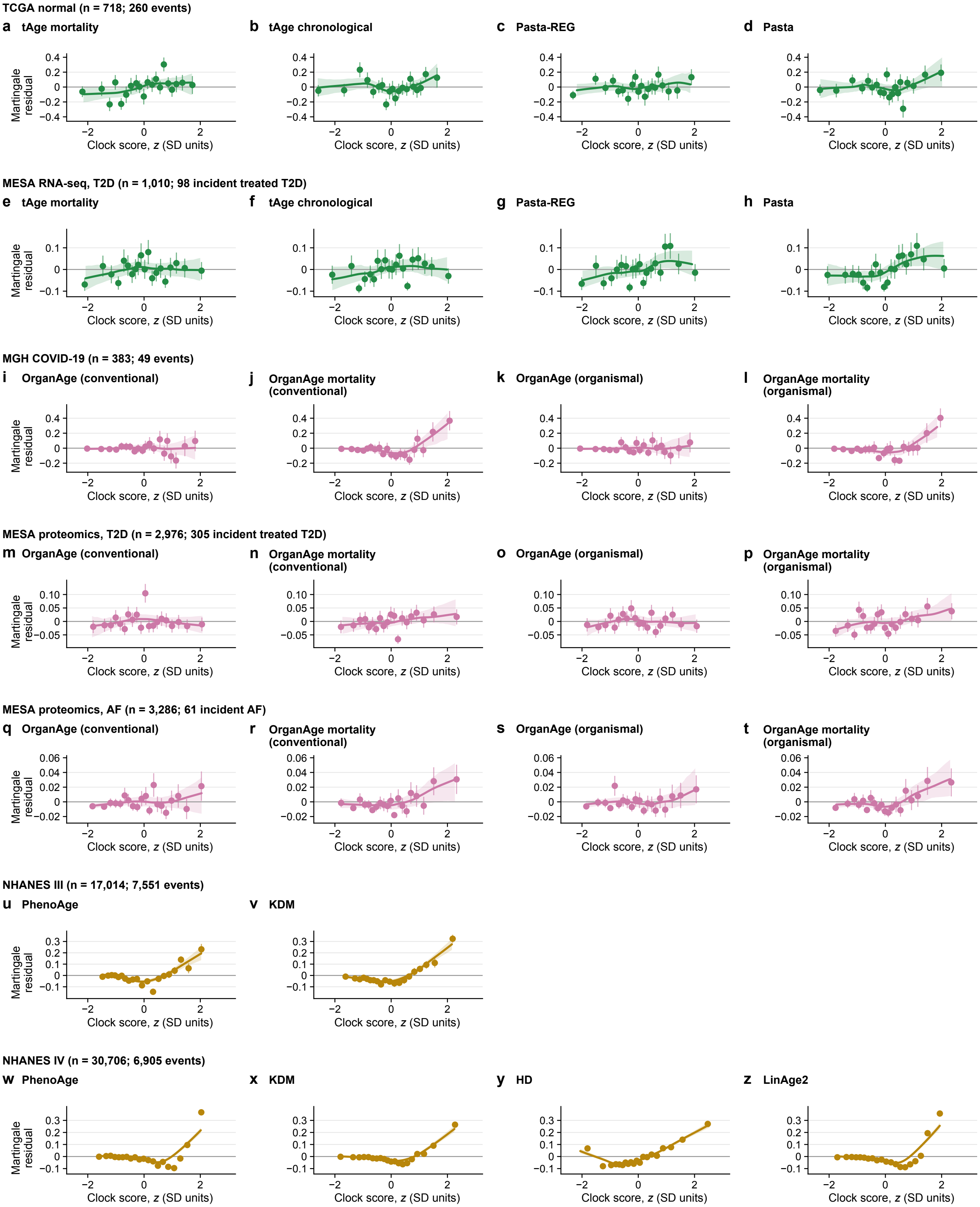


**Extended Data Fig. 11: Martingale residuals against the original score in the 26 transcriptomic, proteomic and blood-chemistry settings.** Each row is one dataset. In MESA, the events are incident treated type 2 diabetes (T2D) or incident atrial fibrillation (AF), and each bin holds at least 50 participants. Other details as in Extended Data Fig. 10.
